# The BlsA-BfmR system participates in entrainment and the circadian clock mechanism of the critical human pathogen *Acinetobacter baumannii*

**DOI:** 10.64898/2026.11.28.769867

**Authors:** Valentín Permingeat, Tomás Braccialarghe, Victoria Abadie, María Laura Migliori, Dayanna Bastidas Iza, Jack Dorling, Rocío Anabel Giordano, Diego Serra, Gisela Di Venanzio, Mario Federico Feldman, Ignacio Spiousas, Bárbara Perez Mora, Antony Nicholas Dodd, Diego Andrés Golombek, María Alejandra Mussi

## Abstract

Circadian rhythms have been identified in non-photosynthetic bacteria, but the functions and mechanisms of the rhythms remain largely unknown. We have recently demonstrated the existence of daily and circadian rhythms in the promoter activity of the *blsA* photoreceptor gene in *A. baumannii*. We have also shown that these temporal programs impact clinically relevant processes such as the activity of antibiotic resistance determinants, while both prior bacterial entrainment and the time of infection critically determine disease progression in a murine skin-wound infection model.

Here, we show daily and circadian regulation of transitions between motility and biofilm-like sessile states during *A. baumannii* macrocolony development, revealing a new temporal dimension for these processes that are critical for its pathogenesis. We further show that both the pilus type I system and photoreceptor BlsA are required for colony growth ring formation. Importantly, rhythmicity is maintained under conditions compatible with warm-blooded hosts, and is also established outside the chamber, indicating that the phenomenon occurs under natural environmental conditions. Interestingly, we also observed variability in clock strength among different strains.

Finally, we establish that BfmR is a critical regulator of endogenous rhythmicity, with its contribution to light entrainment varying between different genetic backgrounds. This, together with the structural conservation of BfmR with the cyanobacterial clock output regulator RpaA, raises the possibility that BfmR represents a previously unrecognized component of the circadian timing mechanism in non-photosynthetic bacteria.

## Introduction

Circadian rhythms are endogenous and entrainable ∼24 h fluctuations in physiological and behavioral processes, and occur across the kingdoms of life. In bacteria, the circadian clock has been characterized in exquisite detail in the cyanobacteria {Swan, 2018 #831}{Kondo, 1994 #835;Abe, 2015 #1064;Furuike Y, 2022 #1066;Furuike, 2022 #1065}. Importantly, circadian rhythmicity has been reported recently in several non-photosynthetic bacteria, with these rhythms being entrainable to environmental cues (zeitgebers) such as light or temperature {Eelderink-Chen, 2021 #818;Sartor, 2023 #991;Sartor, 2022 #1027}{Paulose, 2019 #1001;Paulose, 2016 #819}{Dorling, 2026 #1116}{Dorling, 2026 #1116}. However, circadian clock mechanisms in chemotrophic bacteria remain unknown, given that homologs of the cyanobacterial KaiABC proteins (which represent the basis of the clock in this group) appear to be absent from these organisms.

We recently identified daily and circadian rhythms in the critical human pathogen *Acinetobacter baumannii* {Permingeat, 2025 #1038}. We found that activity of the promoter of the blue light photoreceptor BlsA can be synchronized to 24-hour blue light-dark cycles. Upon release into constant darkness (DD), bacterial populations present free-running circadian oscillations of *blsA* promoter activity, with a period close to 24 hours. Furthermore, BlsA is involved in synchronization to light-dark cycles. Without prior entrainment, *A. baumannii* is rhythmic but for some strains acrophases are not synchronized, behaving as the *blsA* mutant under light-dark cycles {Permingeat, 2025 #1038}. We found that these temporal programs impact important clinically-relevant processes such as the activity of antibiotic resistance determinants, and that both prior bacterial entrainment and the time of infection determine disease progression in a murine skin-wound infection model {Giordano, 2026 #1111}. Furthermore, we showed illumination-dependent rhythmic spatial self-organization in macrocolonies, resulting in colony ring formation resembling motility-biofilm-like transitions {Giordano, 2026 #1111}.

Our data also indicate that the BfmRS two-component system transduces a light signal in *A. baumannii*, with selective involvement of the BfmR and BfmS components depending on the specific cellular process. Both BfmR and BfmS participate in modulation of motility by light, while only BfmR is involved in light regulation of desiccation tolerance {Perez Mora, 2023 #922}. Neither BfmR nor BfmS contain a traditional photoreceptor domain and, most likely, the system senses light indirectly through interaction with a photoreceptor. Our working model is that BfmR acts as a repressor of motility in its phosphorylated state, which is counteracted by BfmS in the dark, most probably by dephosphorylation {Palethorpe, 2021 #811}. This establishes a differential response to illumination that is lost in the absence of the repressor, independently of the light condition {Perez Mora, 2023 #922}. We found that *blsA* induction in darkness depends on BfmS, while *blsA* repression-mainly under blue light at 23°C-involves BfmR {Perez Mora, 2023 #922}. These findings suggest antagonistic roles for BfmS and BfmR in regulating *blsA* expression, potentially allowing the BfmRS system to switch between states of induction and repression in response to light conditions. Chitrakar *et al.*, 2020 solved the X-ray crystal structures of BlsA, showing different conformations in a ground (dark) state vs a photo-activated light state {Chitrakar, 2020 #761}. Interestingly, BfmR physically interacts with BlsA more tightly in the dark than in the light {Chitrakar, 2020 #761}. The BfmRS two-component system has been extensively characterized in *A. baumannii*, and is a central regulator of a global regulatory network that coordinates multiple physiological pathways in this microorganism, coupling cellular physiology to envelope morphogenesis, antimicrobial resistance, biofilm formation, cell morphology and pathogenicity, and has the capacity to cause invasive, drug-resistant infections {Geisinger, 2018 #803}{Tomaras, 2003 #73}. Current evidence indicates that BfmR activity is controlled by phosphorylation of its conserved Asp58 residue. BfmS functions predominantly as a phosphatase, dephosphorylating BfmR and thereby limiting its activity. Phosphorylated BfmR (BfmR∼P) is the transcriptionally active form, promoting dimerization and DNA binding to directly activate or repress genes involved in envelope homeostasis, antimicrobial resistance, virulence, and pilus biogenesis, while unphosphorylated BfmR displays limited regulatory activity {Palethorpe, 2021 #811}{Raustad, 2025 #1117}.

We previously reported rhythmic concentric ring formation in macrocolonies of some *A. baumannii* strains, with extracellular matrix-rich stained rings alternating with unstained ones {Giordano, 2026 #1087}. This reflects periodic transitions between motile and sessile states and is consistent with our findings that blue light inhibits motility, whereas surface spreading is promoted under constant darkness at 23°C {Mussi, 2010 #29}. This provides a convenient, tractable assay to study circadian regulation and light signalling in *A. baumannii*.

Here, we used this approach to systematically analyze several *A. baumannii* wild type and mutant strains, identifying daily and circadian rhythms of the processes underlying this phenotype. We show that the appearance of developmental macrocolony rings entrains to light-dark cycles, that the type I pilus system participates in rhythmic ring formation, that circadian rhythmicity persists under conditions analogous to a warm-blooded host, and that these rhythms occur under naturally fluctuating environmental conditions.

Importantly, we identify components associated with the *A. baumannii* circadian clock. The data indicate that BfmRS modulates the feedback loop of *blsA* expression {Perez Mora, 2023 #922}, whereas BlsA integrates light signals into the regulation of BfmR target genes, suggesting a regulatory interplay between these two systems with feedback events. Because BlsA is required for circadian synchronization, we hypothesized that BfmR might also participate in synchronization and/or rhythmicity. Consistent with this, our results show that endogenous rhythmicity was impaired in *bfmR* mutants, as demonstrated by both luminescence assays and the loss of rhythmic ring formation in macrocolonies as well as genetic complementation. Together, these findings support the notion that BfmR plays a role in the circadian system of *A. baumannii*.

## Results

### Circadian and diel ring formation in multiple strains of *A. baumannii*

We have previously reported the rhythmic formation of rings within macrocolonies under light-dark (LD) conditions. Here we systematically studied different strains under various illumination schemes, to gain knowledge of population behavior in different strains of the species. Strains ATCC 17978 and 19606, as well as clinical multidrug resistant ACICU and Ab1915 strains, produce rhythmic rings daily on macrocolonies under 12h light / 12h dark (LD) entrainment for 6 days (Fig. 1). The number of rings formed under different illumination conditions corresponded to the total number of days under LD cycles (pale coloured rings, Fig. 1). Interestingly, the pattern that occurred under free running conditions of constant blue light illumination or constant darkness (DD), for the same duration, was completely different. Under constant darkness, rhythmic ring formation occurred for some strains, such as 19606 and ACICU (Fig. 1B and D, DD), suggesting a robust endogenous rhythm (Fig. 1B and D, LD). These rings appeared wider than in LD, suggesting that entrainment cycles sharpen the definition of rings boundaries. In comparison, 17978 appears to form ring-like structures under DD, but not under LL (Fig. 1A). Conversely, no rings formed for any of these strains under constant blue light illumination. Interestingly, a reddish color accumulated in strain 19606 under this condition, suggesting the production of extracellular material (Fig 1B, middle panel). Ab1915 formed rhythmic rings under DD only when previously entrained under bLD, but not under constant LL or DD (Fig.1).

**Figure 1.**
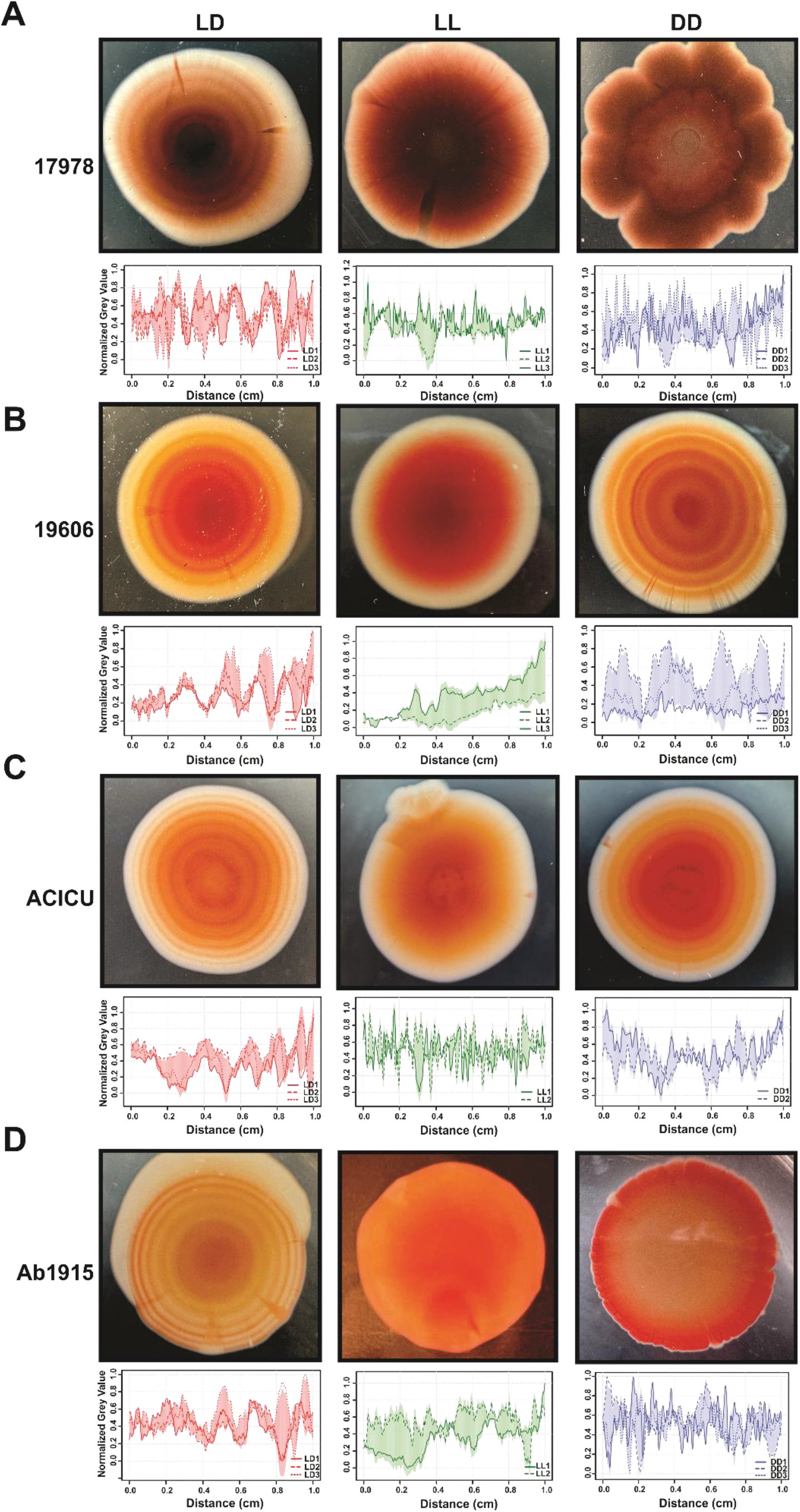
Ring patterns in macrocolonies of model and clinical *A. baumannii* strains under several illumination schemes. ATCC 17978, model strain (A), ATCC 19606, model strain (B), ACICU, clinical multidrug-resistant (C) and Ab1915, clinical multidrug-resistant (D). Cells were incubated under 12LD entrainment for 6 days, or constant conditions LL or DD, in macrocolony media at 23°C. Triplicates of individual strains and conditions are shown in Fig. S1. LD1-3, LL1-3 and LD1-3 indicate biological replicates. A video showing the time lapse was recorded for 19606 strain and is available at Supplemental Movie https://drive.google.com/file/d/1gAWJOB7n2ScAmbQXy1YBFTMjzGzwP12O/view?usp=drive_link.

Taken together, these results demonstrate clear rhythmic ring formation under LD entrainment for all strains. Rhythmic ring formation also occurs under DD for a subset of strains-including model strains and clinical isolates-alongside reduced or absent ring formation for other strains, suggesting natural clock robustness variation. This provides a convenient, tractable assay to study circadian regulation and light signaling in *A. baumannii*.

### Circadian regulation of macrocolony ring formation at environmental temperatures in *A. baumannii*

*A. baumannii* occupies both environmental and infection niches {Jacobs, 2014 #995;Dexter, 2015 #990}. We aimed to determine whether macrocolonies exhibit circadian rhythmicity under environmental temperature conditions. For this, we first subjected ATCC 17978, ATCC 19606, and ACICU strains to 4 days of entrainment under 12bL:12D at 23°C, followed by three subsequent days of constant darkness (3DD) at the same temperature. There was light-regulated ring formation under LD conditions, which persisted after transfer to DD, in a manner consistent with circadian regulation (Fig. 2A). Moreover, time-lapse recording of 19606 and 17978 strains for 4 days of 12bLD followed by three days of constant darkness revealed 28.48 h and 25.6 h periods of ring formation under constant conditions, respectively, demonstrating circadian regulation (Fig. S2 and S3). This is consistent with the rhythms of *blsA* promoter activity in in ATCC 17978 at 23°C {Permingeat, 2025 #1038}, during both entrainment to light and under free running conditions of constant darkness {Permingeat, 2025 #1038}.

**Figure 2.**
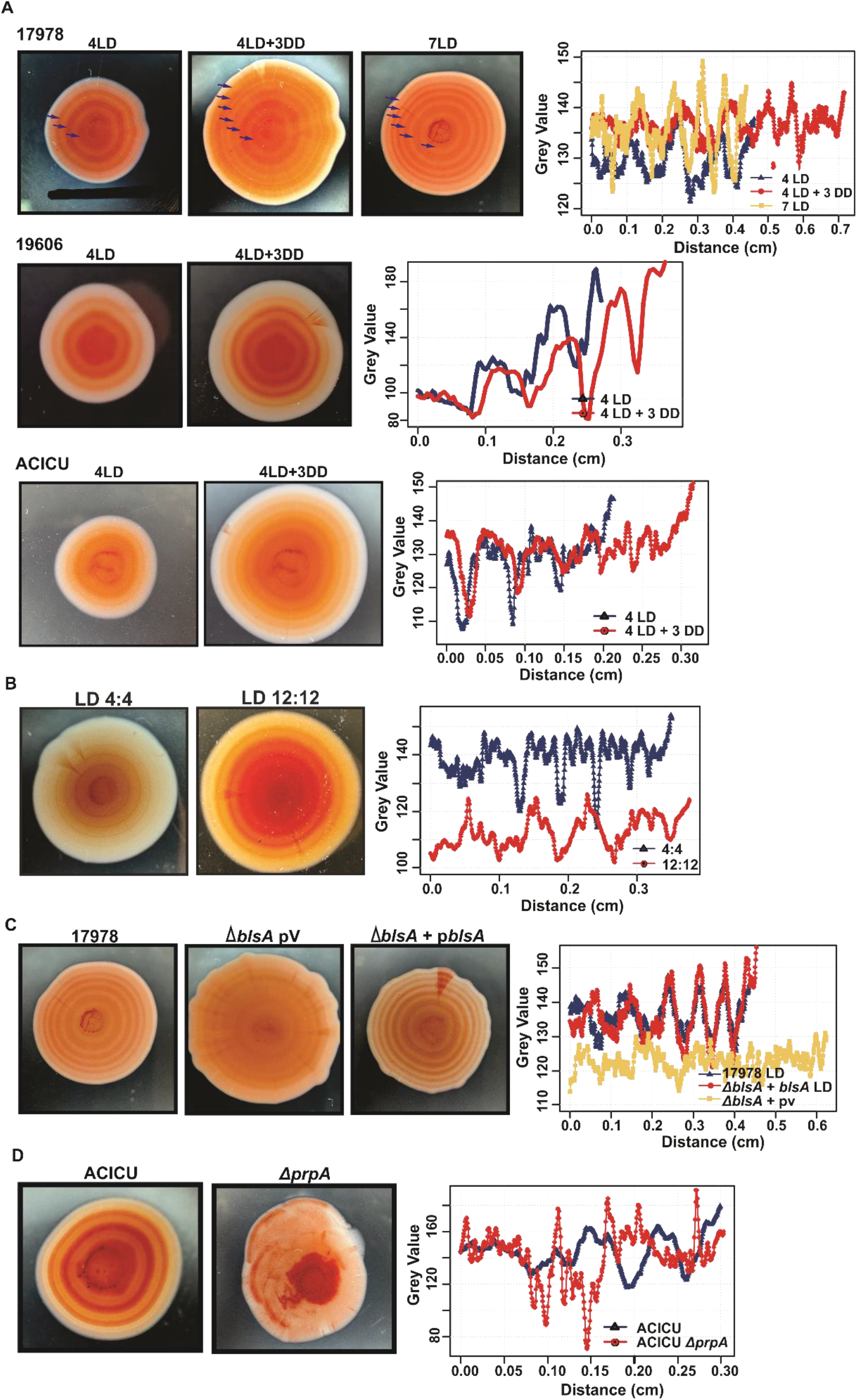
There are circadian rhythms of macrocolony ring formation in *A. baumannii* at environmental temperatures. **A.** Ring formation patterns in macrocolonies of *A. baumannii* ATCC 17978, 19606 and ACICU strains entrained under 12bLD for 4 days and then transferred to 3 days in constant darkness, or kept under 12bLD for 7 days, in macrocolony media at 23°C. Two pictures of the same macrocolonies are shown, one taken at the endpoint of 4LD, while the other at the endpoint of 3DD. The photographs were first transformed to grey scale, and then the differential grey values were quantified from the center to the end of the macrocolony using Fiji (ImageJ), and plotted using the GG plot package available at R {Wickham, 2016 #1110}. Triplicates of each strain and condition are shown in Fig. S4. **B.** Entrainment of rhythmic ring formation to light/dark cycles under conditions of frequency demultiplication. A. 19606 cells were incubated under 4LbD or 12bLD entrainment, for 6 days in macrocolony media at 23°C. The photographs were first transformed to grey scale, and then the differential grey values were quantified from the center to the end of the macrocolony using Fiji (ImageJ), and plotted using the GG plot package available at R {Wickham, 2016 #1110}. **C.** Rhythmic ring formation is compromised in *prpA* mutants. ACICU wild type and *ΔprpA* isogenic mutants were cultured under 12bLD entrainment for 4 days in microcolony media at 23°C. pV indicates the empty plasmid. The photographs were first transformed to grey scale, and then the differential grey values were quantified from the center to the end of the macrocolony using Fiji (ImageJ), and plotted using the GG plot package available at R {Wickham, 2016 #1110}. **D.** BlsA is involved in rhythmic ring generation. Ring formation pattern in macrocolonies of *A. baumannii* ATCC 17978 (left), its isogenic *ΔblsA* mutant (middle), and the complemented *ΔblsA* strain expressing a plasmid-borne wild-type *blsA* allele from its native promoter (right), was examined after 4 days of bLD entrainment in macrocolony medium at 23°C. The photographs were first transformed to grey scale, and then the differential grey values were quantified from the center to the end of the macrocolony using Fiji (ImageJ), and plotted using the GG plot package available at R {Wickham, 2016 #1110}.

### Entrainment of rhythmic ring formation to light-dark cycles

Circadian clocks can entrain to zeitgeber cycles that have a period that is a submultiple of the free running period. This is known as frequency demultiplication, and provides evidence for a functional, entrained, circadian clock under conditions of entrainment {Pregueiro, 2005 #1157}. We evaluated this in *A. baumannii* using entrainment cycles of 4 hours blue light / 4 hours of darkness (4L:4D), for 6 days. Under these conditions, *A. baumannii* formed a dominant ring every 24 h, demonstrating frequency demultiplication (Fig. 2B). Comparing the ring formation patterns under 4LD and 12LD patterns, three rings appeared in between each ring in the 12LD scheme (Fig. 2B). Therefore, whilst ring formation follows light-dark cycles, transient responses to LD cycles are superimposed onto a 24 h oscillation, and likely correspond to masking.

### Diel cycles of macrocolony ring formation require BlsA

We reasoned that the rhythmic ring formation pattern under LD cycles might require BlsA, because this photoreceptor mediates light sensing and circadian synchronization for entrainment to light under environmental temperatures {Mussi, 2010 #29; Permingeat, 2025 #1038}. In addition, BlsA is required for photoregulation of type I pilus-mediated motility in swimming media {Wood, 2018 #428}. Consistent with this hypothesis, the *ΔblsA* mutant profoundly altered the pattern of ring formation under LD conditions (Fig. 2C) in a manner that is consistent with previous investigation of bioluminescent reporters for *blsA* promoter activity {Permingeat, 2025 #1038}. Complementation of the *ΔblsA* mutant (reintroduction of *blsA* on a plasmid, under the control of its native promoter), fully restored rhythmic ring formation. Therefore, this demonstrates that BlsA is required for light perception and synchronization of this developmental phenotype by light. (Fig. 2C).

### Rhythmic ring formation in microcolonies requires type I pilus

Motility in the swimming media that was used to culture the macrocolonies depends on type I pilus at 23°C, because the Δ*prpA* mutation in the pilin subunit abolishes photoregulated motility {Wood, 2018 #428}. We studied the impact of a Δ*prpA* mutation upon macrocolony ring formation by the ACICU strain {Tamadonfar, 2023 #994}. Under this condition, Δ*prpA* impairs ring formation (Fig. 2D), demonstrating a requirement for the type I pilus system and motility for diel cycles of ring formation in *A. baumannii*. Essentially, the *prpA* mutant interferes with an output pathway that is positioned downstream of the clock.

### Circadian rhythms persist after a temperature transition from 23 to 37°C in *A. baumannii*

A crucial question in the study of circadian rhythms in pathogenic bacteria is of whether circadian rhythms established under environmental, light-entrained conditions persist under host-relevant conditions, such as darkness at 37 °C. To address this, we entrained *A. baumannii* ATCC 19606 for 4 days to LD at 23°C, and then switched to DD at 37°C for two further days. This demonstrated that ring formation continued to oscillate after transfer to host-relevant conditions, suggesting that the endogenous rhythm was maintained (Fig. 3A). In contrast, no rhythm occurred when this strain was first entrained to LD at 37 °C, nor after its transfer to DD. In contrast, rhythmic ring formation established under LD at 23 °C persisted under DD at 37 °C (Fig. 3A). This suggests that following entrainment to LD at 23 °C, the rhythms occurring at 37 °C under DD derive from the prior entrainment, indicating that circadian rhythms established under environmental conditions can persist within the host.

**Figure 3.**
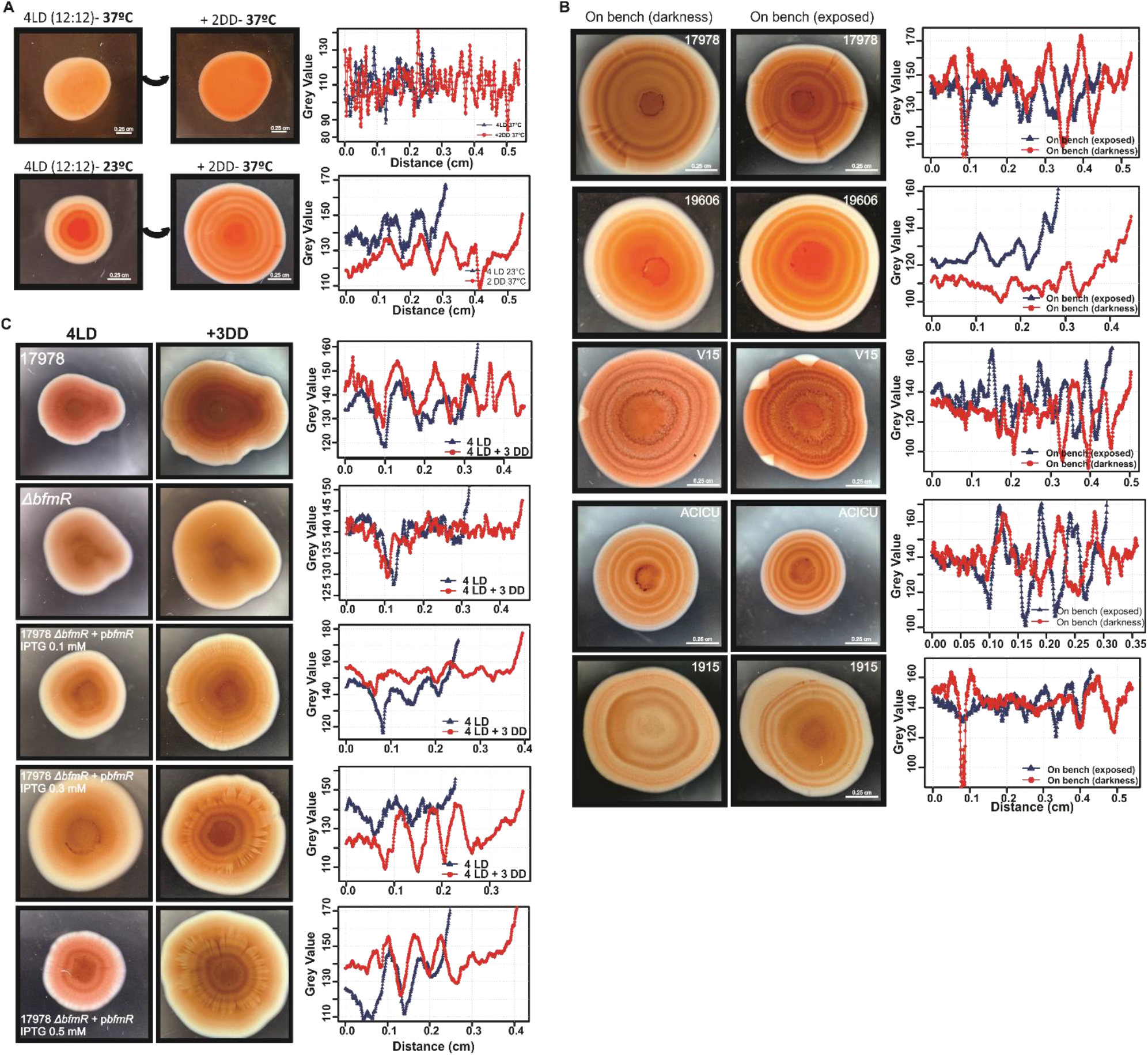
Rhythms entrained under environmental conditions persist under host-like conditions. **A.** ATCC 19606 bacteria were cultured under 12bLD entrainment for 4 days at 23°C and then switched to DD for 2 further days at 37°C, in macrocolony media. The photographs were first transformed to grey scale, and then the differential grey values were quantified from the center to the end of the macrocolony using Fiji (ImageJ), and plotted using the ggplot2 package available at R {Wickham, 2016 #1110}. Triplicates are shown in Fig. S5. **B. Rhythms occur in *A. baumannii* under naturally fluctuating conditions.** Bacteria were cultured for 6 days in microcolony media on the bench exposed to environmental illumination and temperature conditions (right column) or incubated in the same place in constant darkness (left column). The photographs were first transformed to grey scale, and then the differential grey values were quantified from the center to the end of the macrocolony using Fiji (ImageJ), and plotted using the ggplot2 package available at R {Wickham, 2016 #1110}. Triplicates of each strain and condition are shown in Fig. S6. **C. BfmR is required for rhythmic ring formation.** Ring patterns in macrocolonies of *A. baumannii* ATCC 17978, its isogenic *ΔbfmR* mutant, and the complemented *ΔbfmR* strain carrying a plasmid-borne wild-type *bfmR* allele expressed from an IPTG-inducible promoter, following 4 days of bLD entrainment and 3 days in DD at 23°C. The photographs were first transformed to grey scale, and then the differential grey values were quantified from the center to the end of the macrocolony using Fiji (ImageJ), and plotted using the ggplot2 package available at R {Wickham, 2016 #1110}.

### Rhythms in *A. baumannii* occur under naturally fluctuating conditions, outside the incubator

We wished to determine whether rhythms in *A. baumannii* can be established and maintained outside the incubator, in naturally fluctuating environmental conditions. For this, we inoculated plates and incubated them on the laboratory bench, allowing macrocolony formation under natural daily rhythms in light and temperature, or alternatively in darkness under the same temperature conditions. Our results show the presence of organized rings in multiple different strains (17978, 19606, ACICU, 1915, V15), both when exposed to environmental illumination and under constant darkness from the beginning of the experiment (Fig. 3B). Interestingly, under constant darkness, the presence of rhythms was observed, which could result from endogenous rhythms or temperature entrainment/masking (Fig. 3B). These rhythms seemed to be synchronized into sharper rhythmic rings by the light zeitgeber (Figure 3B, exposed).

### BfmR and BfmS transduce a rhythmicity signal

BlsA is the photoreceptor responsible for light sensing and signal transduction at environmental temperatures {Perez Mora, 2023 #922;Tuttobene, 2018 #422;Golic, 2019 #622;Tuttobene, 2021 #799;Tuttobene, 2021 #879;Muller, 2017 #72;Arana, 2023 #968;Mussi, 2010 #29;Tuttobene, 2019 #596;Pezza, 2019 #685;Ramirez, 2015 #36}, and it also participates in entrainment of the *A. baumannii* clock to light {Permingeat, 2025 #1038}. Because circadian ring formation is lost in *blsA* mutants and *blsA* expression is rhythmic {Permingeat, 2025 #1038}, we analyzed the transcriptional regulation of *blsA* to find circadian clock-associated mechanisms in *A. baumannii*. First, to understand *blsA* transcriptional regulation, we studied *blsA* promoter activity in a *blsA* mutant using a luciferase reporter. We found that *blsA* promoter activity is severely impaired in the *blsA* mutant, compared with the wild type (Fig. S7). This indicates that BlsA activates its own transcription, either directly or indirectly, and that BlsA feeds back on itself to reinforce its expression (Fig. S7). In turn, the BfmRS system transduces a light signal both at 23 and 37°C, repressing *blsA* expression at 37°C, and modulating its expression at 23°C {Perez Mora, 2023 #922}. Moreover, BfmR physically interacts with BlsA more tightly in the dark than under blue light {Chitrakar, 2020 #761}, with the current model proposing that BlsA and BfmRS together regulate *blsA* expression, as well as other BfmRS-target genes (Fig. 5 B-C) {Geisinger, 2018 #803}{Raustad, 2025 #1117}{Palethorpe, 2021 #811}. BlsA thus antagonizes BfmR functioning most markedly in the dark (Fig. 5B, C). Since *bfmR* modulates *blsA* expression, we considered that it may play a role in the generation of oscillations, or alternatively act as an intermediary in the clock-associated BlsA-light signal transduction cascade.

To study the role of BfmR in daily and circadian rhythms, we evaluated rhythms in *blsA* promoter activity, in wild type and *bfmR* mutants on both ATCC 17978 and V15 backgrounds. In 17978, the *ΔbfmR* mutant loses both synchronization to LD as well as endogenous rhythmicity when released into free running conditions (DD) (Figure 4A-E). Under LD, 41 microplate wells were synchronized from a total of 62 wells (66.12%) in the wild type, whereas only 5 wells from 62 (8%) were synchronized in the *ΔbfmR* mutant. Under DD, 27 wells were rhythmic from a total of 62 wells (43%) in the wild type, whereas only 3 of 62 wells (4.8%) were rhythmic in the *ΔbfmR* mutant (Figure 4 and Table S1).

**Figure 4.**
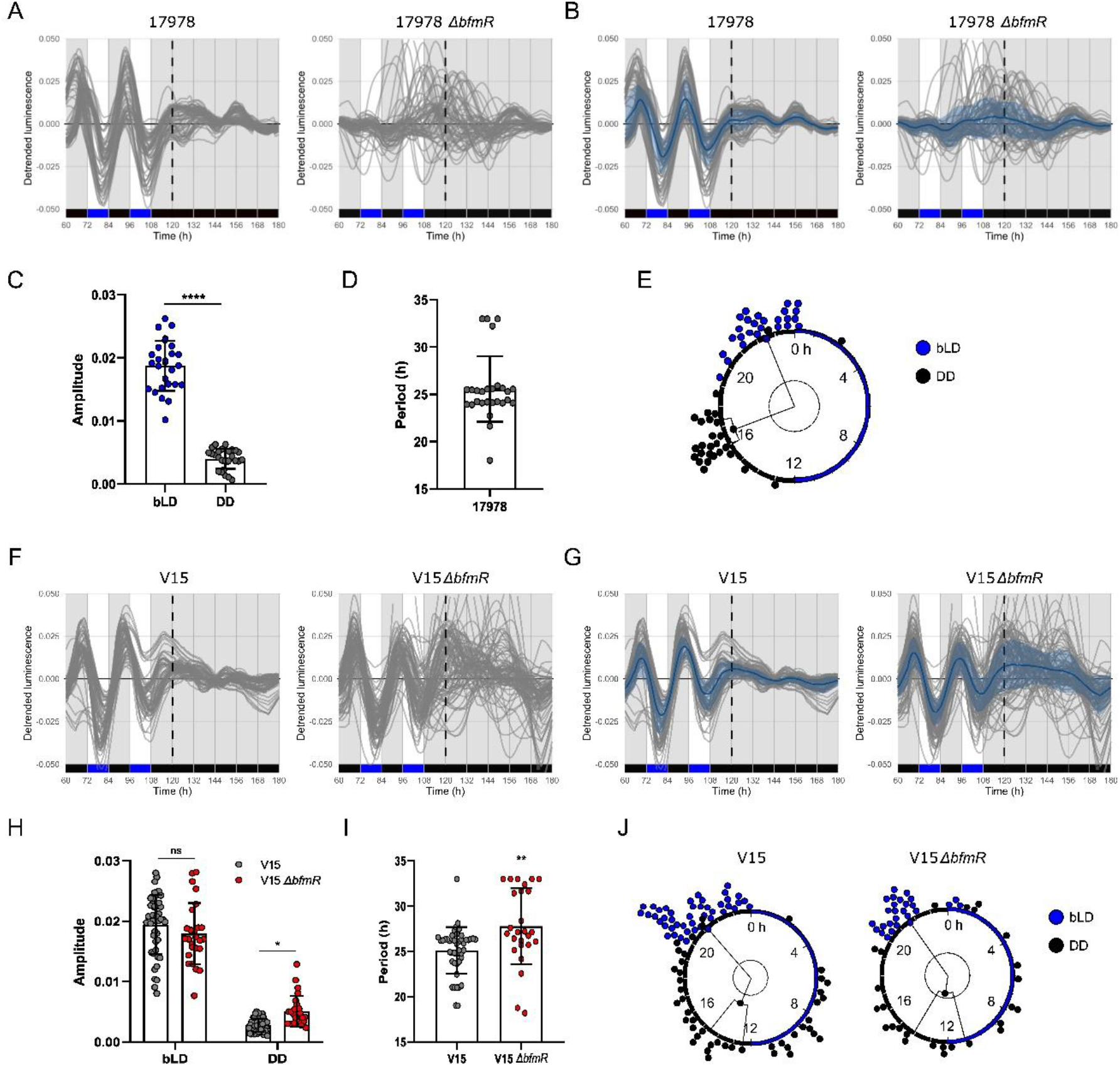
A-E. BlsA promoter-driven luminescence rhythmicity is impaired in *A. baumannii ΔbfmR* mutants under entrained and free-running (FR) conditions. **(A-E)** Reporter activity of *A. baumannii* 17978 and *ΔbfmR* pLPV1Z-p*blsA::luc* populations. **(C-E)** Correspond to wild type strain. **(F-J)** Reporter activity of *A. baumannii* V15 and *ΔbfmR* pLPV1Z-p*blsA::luc* populations. **(A, F)** The graphs shows all traces of two independent experiments for each strain (*A. baumannii* 17978 pLPV1Z-p*blsA::luc*, n = 62; *A. baumannii* 17978 *ΔbfmR* pLPV1Z-p*blsA::luc*, n = 62; *A. baumannii* V15 pLPV1Z-p*blsA*::*luc*, n = 63; V15 *ΔbfmR* pLPV1Z-p*blsA*::*luc*, n = 86). Luminescence signals from the individual wells are represented in grey lines. The cultures were incubated in bLD cycles for 4 days and then released to DD. Black/blue bars indicate dark/blue light periods, respectively. **(B, G)** Luminescence signals are shown as all traces and as mean ± SD (blue line and shaded areas, respectively). **(C, H)** Mean amplitude of the luminescence rhythm of rhythmic populations of *A. baumannii* 17978 pLPV1Z-p*blsA::luc* (n = 27), or *A. baumannii* V15 pLPV1Z p*blsA*::*luc* (n = 45) and V15 *ΔbfmR* pLPV1Z-p*blsA*::*luc* (n = 26). Data are shown as mean ± SD. Paired t-test or Two-way ANOVA followed by Sidak’s multiple comparisons test, respectively. ****p < 0.0001, *p = 0.0268, ns = non-significant. **(D, I)** Mean endogenous period of rhythmic populations of *A. baumannii* 17978 pLPV1Z-p*blsA::luc* (25.5 ± 3.5 h, n = 27) or *A. baumannii* V15 pLPV1Z-p*blsA*::*luc* (25.05 ± 2.14 h, n = 45) and V15 *ΔbfmR* pLPV1Z-p*blsA*::*luc* (25.38 ± 2.89 h, n = 26). Data are shown as mean ± SD. Wilcoxon rank sum test, ns = non-significant. **(E, J)** Rayleigh plots showing the phase of the bioluminescence peak under cyclic conditions (bLD, blue dots) and the bioluminescence peak on the first day of release to free running conditions (DD, black dots) for the rhythmic population: *A. baumannii* 17978 pLPV1Z-p*blsA::luc* (bLD: ZT22.5 ± 0.2 h, R = 0.95 and DD: CT16.6 ± 0.4 h, R = 0.85; n = 27); *A. baumannii* V15 pLPV1Z-p*blsA*::*luc* (bLD: ZT20.58 ± 0.60 h, R = 0.97 and DD: CT6.48± 2.87 h, R = 0.69; n = 45) and V15 *ΔbfmR* pLPV1Zp*blsA*::*luc* (bLD: ZT21.61 ± 0.89 h, R = 0.84 and DD: CT4.79±6.06 h, R = 0.48; n = 26). Radial lines represent the average peak phase of pLPV1Z-p*blsA::luc* activity (mean vectors for the circular distributions) of each group. The length of the vector represents the extent of phase clustering, while the angle of the vector represents the mean phase. Individual data points are plotted outside the circle. The central circle represents the threshold for p = 0.05. Bacteria were grown at a constant temperature of 23 °C. Analysis included two biological replicates (Fig. S8). n = total number of samples; 1 sample = 1 well of a 96-well plate. n rhythmic = number of samples exhibiting circadian rhythmicity under free-running conditions. Under bLD conditions, any luminescent signal of a sample with a period of 24 h and an R2 adjustment ≥ 0.5 was considered to be “synchronized”. In the case of DD conditions, any luminescent signal with a period range between 18 and 33 h and an R2 adjustment ≥ 0.5, which had previously synchronized to the bLDcycle, was considered to be “rhythmic”. We considered “entrained” samples to be those rhythmic samples whose acrophases in FR conditions had a difference of less than 3 h with respect to that of the entrainment conditions.

In V15, we found that both the wild type and *ΔbfmR* strains synchronize to the LD cycles, where 88% (wild type) and 69% (*ΔbfmR*) of wells were synchronized (Fig. 4F-J). However, endogenous rhythmicity was severely affected in *bfmR* mutants when released into free running conditions (DD) (Figure 4A, B): 45 microplate wells were rhythmic from a total of 63 wells (71.42%) in the wild type, whereas only 26 of 86 total wells (30.2%) were rhythmic in the *ΔbfmR* mutant (Figure 4 and Table S1).

We also investigated rhythmic macrocolony ring formation in several mutants. While the ATCC 17978 strain produced rings during 4 days in LD and 3 days in DD at 23°C (Fig. 3C); no rings formed in *ΔbfmR* mutants under either condition (Fig. 3C), which is consistent with the luminometry data. Complementation of *ΔbfmR* with a plasmid copy of the wild type *bfmR* allele from an IPTG-inducible promoter restored circadian rhythmic ring formation, indicating that BfmR is necessary for circadian rhythmicity (Fig. 3; CT:25.33 determined by time lapse available at Fig. S9). Interestingly, increasing IPTG concentrations produced more defined rings both under 4LD+3DD conditions (Figure 3C) or 7LD conditions, suggesting a dose-dependent effect of BfmR on rhythmic robustness (Fig. S10). Knockout mutations of *blsA*, *bfmR* and *bfmS* retain biofilm formation and motility (Fig. S11) {Mussi, 2010 #29}, demonstrating that altered or absent ring patterns are not due to impairment in these processes. Together, this indicates that BfmR is involved in daily and circadian rhythmic ring formation in 17978, as we did not observe ring formation under LD and DD in the mutants.

In V15 and *ΔbfmR* strains, the ring patterns formed within macrocolonies were also consistent with luminometry data (Fig. 4 F-J and Fig. S12). While V15 forms rings both under 4LD and further 3DD, it is very interesting that the *ΔbfmR* mutant can form rings under LD (Fig. S12). This demonstrates that it retains the ability to synchronize to the zeitgeber, consistent with observations from luminometry experiments (Fig. 4F-J), whereas the absence of rings under constant DD conditions indicates a loss of endogenous rhythmicity in this mutant (Fig. S12). Expression of a wild type copy of *bfmR* from an inducible plasmid restored the ability of V15 to form rings under DD, further demonstrating that BfmR is necessary for endogenous rhythmicity (Fig. S12). Interestingly, similar behavior was observed for other promoters such as the one directing expression of lipid modification enzymes including cyclopropane fatty acid synthases, stearoyl CoA 9-desaturase or phospholipid methyltransferase domain-containing protein, among others, described for ATCC 19606 in Mûller *et al.*, 2017 {Muller, 2017 #72}. In fact, cloning the homolog lipid promoter present in V15 strain upstream of a lux reporter and assaying its activity in V15 wild type strain demonstrated that this operon expresses in antiphase to the *blsA* transcript and exhibits daily and circadian rhythms with high amplitude in LD, which is compatible with strong expression difference between light and darkness reported previously {Muller, 2017 #72}. Similar to the *blsA* promoter in V15, the lipid promoter activity also showed synchronization to the light zeitgeber while also lost rhythmicity in the *ΔbfmR* mutant (Fig. S13). Overall, loss of rhythmicity in *bfmR* mutants was observed for different strains and different rhythmic promoter reporters, even in antiphase, despite the connection between light entrainment and rhythmicity varying among strains.

### BlsA shows N-terminal homology to RpaA

HHpred {Burley, 2021 #1108} was used to identify distant BfmR protein homologs, and infer conserved domains and putative protein functions through hidden Markov model (HMM–HMM) sequence profile comparisons. Our HHpred analyses identified a 99.91% probability hit (e-value 4.5 x 10^-20^) to RpaA from *Synechococcus elongatus* PCC 7942, which is positioned in the output pathway from the *S. elongatus* circadian clock {Fleming, 2018 #1161}{Takai, 2006 #1162}.

Based on this result, we further studied the structural homology between the two proteins. Structural alignments revealed considerable structural conservation between the N-terminal receiver domains of *A. baumannii* BfmR (PDB: 5HM6 chain A) and RpaA from *S. elongatus* PCC 7942 (PDB: 9DVT chain R) (Figure 10). PyMOL alignments using the first 125 amino acids of RpaA yielded a Root Mean Square Deviation (RMSD) of 0.924 Å over 596 aligned atoms, supporting a strong similarity between the receiver domains of both response regulators (Figure 10). Visualization of the aligned structures showed extensive overlap throughout the core α/β receiver fold, with most residues displaying minimal Cα-Cα deviations, indicative of highly conserved spatial organization. Regions with larger deviations were restricted to peripheral segments and terminal regions, whereas the central structural scaffold was conserved (Figure 5A). Importantly, the conserved architecture extended to the predicted phosphorylation sites. Asp58 of BfmR aligned spatially with the phosphorylated Asp53 residue of RpaA, with both occupying equivalent positions within the active site region of their respective receiver domains. The phosphorylated Asp53 residue of RpaA, resolved in the crystal structure, overlapped closely with Asp58 in BfmR, supporting conservation of the phosphoacceptor core and overall receiver-domain organization between both proteins (Figure 5).

**Figure 5.**
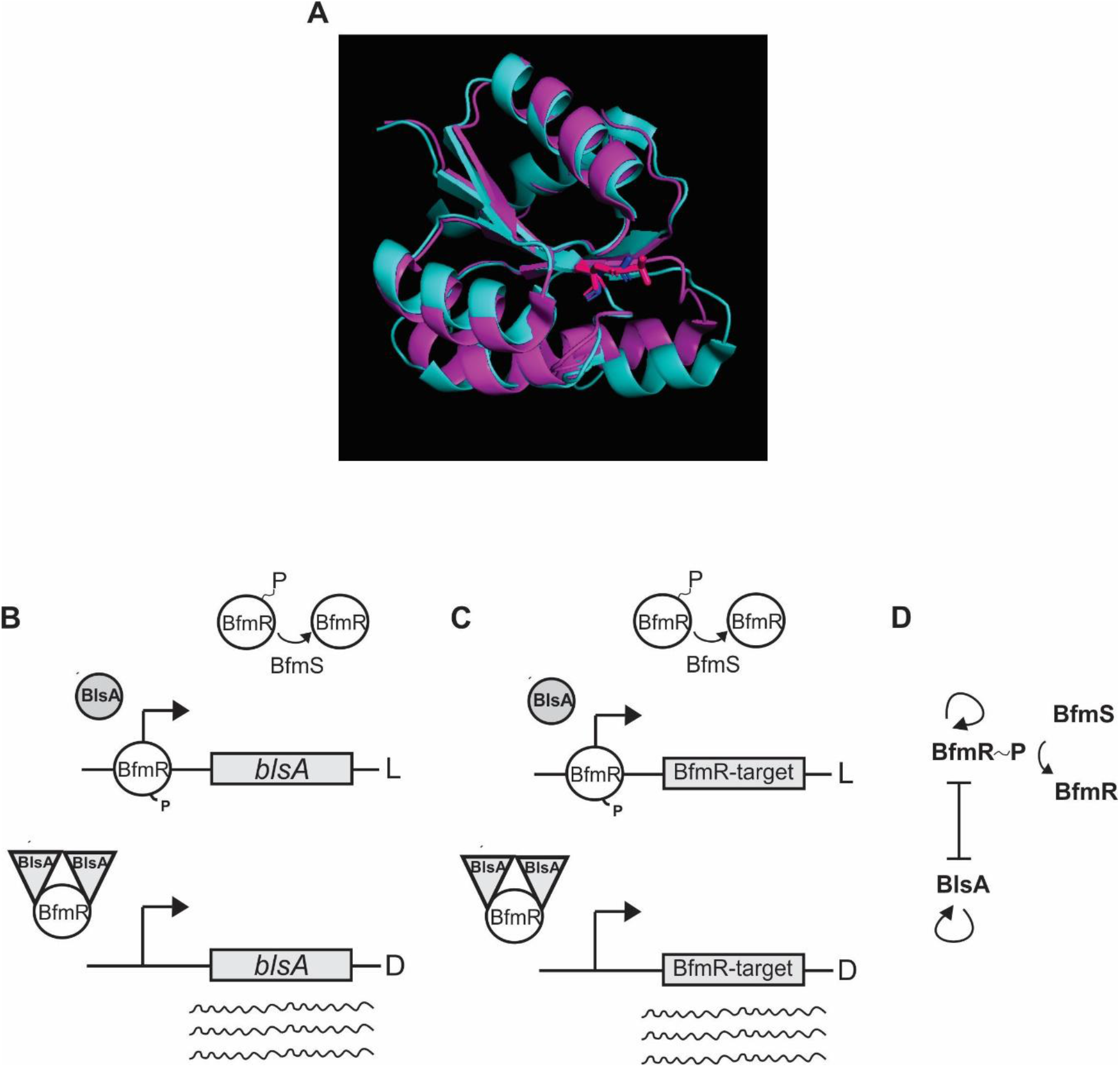
**A.** Structural alignment of the N-terminal regions of BfmR and RpaA using the Open-Source PyMOL Molecular Graphics System (Schrödinger, LLC). Cyan and magenta represent the RpaA and BfmR structures, respectively. Wavy lines below genes indicate RNA production. **B.** Working model based on evidence from various publications depicting blsA expression regulation by BfmR in *A. baumannii*, and the involvement of BlsA and BfmRS in the process {Perez Mora, 2023 #922}{Chitrakar, 2020 #761}{Mussi, 2010 #29}. **C.** Working model based on evidence from different publications depicting blsA integration of a light signal in BfmR-regulated genes in *A. baumannii* {Perez Mora, 2023 #922}{Chitrakar, 2020 #761}{Squire, 2022 #885}. **D.** Working model indicating regulatory interactions and feedback loops among described components of the system.

## Discussion

Guided by knowledge of BfmR regulation of expression of rhythmic genes such as *blsA,* we hypothesized that BfmR may function as a clock component or clock output, in addition to a component of the BlsA-light signal transduction system. Consistent with this idea, our data indicate that BfmR impairs endogenous rhythmicity under constant conditions (DD). Interestingly, studies on different strains revealed that BfmR may also participate in synchronization to the light zeitgeber. Our data also show differential interaction between BfmR and the BlsA-synchronization/entrainment machinery responding to light. In particular, our results indicate that in some strains- such as 17978- BfmR and BlsA are members of the same light synchronization cascade, while in others (e.g. V15), BfmR and BlsA appear dissociated. Since BfmR is involved in the generation of endogenous rhythmicity, we wondered whether BfmRS could be a *bona fide* clock output. A previous study established a set of criteria for candidate clock components and oscillators {Aronson, 1994 #1160}, and we compared our results with these criteria to evaluate whether they are fulfilled by the components of our system (Table S2). From that analyses, we can conclude that for BfmR, its mutation meets the criterion of abolishing normal rhythmicity (criteria i) (Fig. 3C, 4, S8 and S13), that induced changes in the amount of BfmR acts by feedback to change its expression levels (criteria iii) {Palethorpe, 2021 #811}{Draughn, 2018 #866}{Raustad, 2025 #1117}, that changes in the amount of BfmR reset the macrocolonies rhythm (criteria iv), and finally prevention of BfmR oscillation due to overproduction results in loss of rhythms in macrocolonies (criteria v) (Fig. 3C). However, demonstrating that the amount (or activity) of the component oscillates in a self-sustained manner, with an appropriate periodicity, remains to be demonstrated (criteria ii). Whilst some aspects remain to be clarified, this set of evidence suggests that BfmR could be a genuine clock component in *A. baumannii*.

Our data indicate that *blsA* is positively autoregulated through its gene product, BlsA, thereby establishing a positive feedback loop (Fig. S7). This, together with previously published evidence, suggests the working model shown in Fig. 5C-D. In this, BfmR represses *blsA* expression under both blue light and in darkness at 23°C {Perez Mora, 2023 #922}. However, BlsA and BfmR interact with higher affinity in the dark than under blue light {Chitrakar, 2020 #761}. This sequestration of BfmR relieves repression of *blsA* expression under darkness, raising *blsA* expression in the dark compared with blue light {Mussi, 2010 #29}(Fig. 5B). BfmS contributes to the dephosphorylation of BfmR, and there is evidence strongly suggesting BfmR is likely more phosphorylated under blue light {Perez Mora, 2023 #922}. Since BfmRS is a central regulator of *A. baumannii* physiology, we speculate that BlsA similarly integrates light information into the regulation of additional BfmR target promoters and downstream physiological processes, consistent with the light signaling function we reported previously for BfmRS (Fig. 5B-D) {Perez Mora, 2023 #922}. In fact, similar target processes have been reported to be regulated by both BlsA and BfmR. For example, both systems modulate antioxidant enzyme expression, biofilm formation, the quorum network and virulence {Squire, 2022 #885}{Krasauskas, 2019 #813}. Interestingly, type I pilus has been shown to be involved in photoregulation of motility in a BlsA-dependent manner {Wood, 2018 #428}. In this context, we detected a BfmR box in *prp*-operon promoter compatible with the ones described by {Raustad, 2025 #1117}. Consistently, the data presented here show the involvement of pilus type I in the rhythmic ring transitions between motility and sessility observed in macrocolonies.

Here, we systematically analyzed ring formation rhythmicity in macrocolonies of different *A. baumannii* wild type and mutant strains, confirming daily and circadian-regulated rhythms of these processes that are relevant related to *A. baumannii* pathogenicity (e.g. motility and biofilm formation). Specifically, we demonstrate that ring production entrains to light-dark cycles depends on the pilus type I system, which has been previously shown to be involved in photoregulation of motility in *A. baumannii* {Wood, 2018 #428}.

Furthermore, we developed the macrocolony assay as a simple, robust, and visual approach for studying bacterial circadian rhythms, allowing analysis of large numbers of samples and having the potential for extension to other bacterial species. Therefore, this assay permits rapid screening of a wide collection of strains and species, enabling population and evolutionary studies, such as those examining the distribution and robustness of clocks among populations and various taxa.

Interestingly, under free running conditions (DD), we identified variability in clock robustness among strains. For example, in Fig. 1, strains 19606 and ACICU form clear daily rings under DD, whereas Ab1915 requires prior entrainment to induce circadian rings formation. 17978 was shown to present circadian expression of *blsA* expression when entrained to LD {Permingeat, 2025 #1038}, whereas individual microplate wells become incoherent from each other when incubated in DD from the beginning of the experiment. This previous result is consistent with the absence of clear rings in 17978 under DD, likely due to a lack of phase coherence between acrophases under this condition. This opens interesting questions about the physiological relevance of this variation in clock robustness, and how this relates to lifestyles of different strains and the environments to which they are adapted.

Interestingly, there was rhythmic ring formation outside the incubator, on the laboratory bench, under natural light/dark cycles. This suggests that circadian ring formation is not restricted to controlled conditions, and also occurs under environmentally relevant fluctuations in the ambient light and temperature. Because the ring patterns differed from those produced in controlled conditions for some strains (Fig. 5B), it appears that that light may not be the sole zeitgeber under these conditions. For example, natural temperature or light intensity fluctuations may also contribute to entrainment. This was particularly evident for strains such as 17978, which did not produce rings rhythmically under DD in an incubator, but has robust rhythmic ring formation in a naturally fluctuating environment in DD.

We speculate that the distinct macrocolony morphologies between strains (e.g., evenly spaced rings versus a larger motility area near the inoculation site, in ATCC 17978 and 19606, compared with V15 or Ab1915 (Fig. 3B, bench conditions and Fig. S12) may reflect strain-specific differences in motility rates at particular growth phases, as well as differences in biosurfactant and extracellular material production. Together with environmental factors such as humidity, these strain-specific properties may ultimately shape macrocolony behavior and morphology in this assay. This is particularly pertinent for *A. baumannii*, which has considerable heterogeneity between strains, and has similarities to the substantial differences in colony development that occur between different strains of *B. subtilis* {Dorling, 2026 #1116}.

Interestingly, circadian rhythmicity was maintained after transfer from environmental entrainment to warm-blooded host compatible constant conditions, strongly suggesting that clock entrainment achieved within environmental conditions could be maintained in the host. This could have profound impact on infections on warm-blooded hosts and their treatments, particularly given that the *A. baumannii* clock influences infection outcome {Giordano, 2026 #1111}.

Our results further show that there is a dose-dependent effect of BfmR expression upon rhythm robustness (Fig. 3C and Fig. S10), which is reminiscent of recent findings for cyanobacterial RpaA {Liu, 2026 #1112}. Deletion of *rpaA* simultaneously abolished the bioluminescence rhythmicity and rhythmic extracellular vesicle (EV) production, whereas overexpression of *rpaA* enhances the output of circadian clock signals in a dose-dependent manner and markedly increases the bioluminescence intensity and EV production while maintaining the normal circadian oscillation patterns {Liu, 2026 #1112}. In this context, differences in *bfmRS* expression, BfmR protein abundance, and BfmR phosphorylation status have been reported across *A. baumannii* genetic backgrounds and experimental conditions {Palethorpe, 2021 #811}{Perez Mora, 2023 #922}{Raustad, 2025 #1117}. This prompts us to speculate about whether differential BfmR levels or activities determine differential clock robustness in different backgrounds, opening questions about its ecological/pathophysiological significance. We also identified analogy between BfmR and RpaA at the structural, functional and regulatory levels. Further studies will be necessary to determine whether this mechanism is conserved in other chemotrophic bacteria, and whether BfmR acts as a core clock component and clock output at the same time in these organisms. The involvement of BlsA in *A. baumannii* circadian rhythm synchronization marks an idiosyncratic difference with cyanobacterial clocks, in which no photoreceptor has been shown to modulate the clock, with this instead occurring through outputs of photosynthetic activity.

BfmR is highly conserved among *A. baumannii* strains {Russo, 2016 #858}. Primary sequence searches identify that the closest homologs are putative proteins in *Alkanindiges*, *Psycrobacter*, *Moraxella* and *Pseudomonadales* sp. In *B. subtilis*, HHpred {Zimmermann, 2018 #1114} identified NP_391202.2, encoding the YvrH protein, as the closest homolog. The YvrG/YvrH two-component system regulates genes involved in cell-envelope homeostasis, including teichoic acid modification (*dltABCDE*), cell-surface proteins, autolysis (*lytABC*), and the extracytoplasmic sigma factor *sigX* {Serizawa, 2005 #1115}. Interestingly, BfmR and YvrH seem to be related to cell envelope and morphology in both *A. baumannii* and *B. subtilis*.

Importantly, BfmR has been shown to be essential for infection *in vivo* {Umland, 2012 #863}. It was later shown that this phenotype is mediated, at least in part in some strains, by enabling bacterial growth in human ascites fluid and serum {Russo, 2016 #858}. Moreover, Wang et al., 2014 identified BfmR and BfmS playing an important role in lung persistence during pneumonia {Wang, 2014 #857}. In this context, it would be thus interesting to address the contribution of the circadian clock in these important processes.

## Methods

### Light settings

Bacterial samples were exposed to blue light emitted by nine-LED (light-emitting diode) arrays with an intensity of 6 to 10 μmol photons/m^2^/s and peak emission centered at 462 nm. Light intensity was measured using a radiometer/photometer (Flame-T, OceanOptics). Temperature was set at 23°C and fluctuations in the incubator were less than 0.5°C.

Zeitgeber (i.e., “time giver” or entraining agent) time 0 or ZT0 (7:00 am) indicates the time at which lights were turned on. Photo and thermal conditions were controlled with an I-291PF incubator (INGELAB, Argentina) and temperature was monitored using DS1921H-F5 iButton Thermochrons (Maxim Integrated, USA).

### Plasmid construction

The homolog promoter region of the lipid modification operon corresponding to strain ATCC 19606 genes DJ41_22 to DJ41_32 {Muller, 2017 #72} was amplified from strain V15 using primers lipid_EcoRI_FW (5′- GAATTCagtattacaaattgaacgtgt-3′) and lipid_BamHI_REV (5′- GGATCCaagacttccgtgaaatataaa-3′). Primers were purchased from Integrated DNA Technologies, USA. High-fidelity polymerase chain reaction products were digested with EcoRI and BamHI enzymes (Promega) and cloned into the corresponding sites of pLPV1Z harboring the promoterless luxABCDE genes {Lucidi, 2019 #1008}. The correct construction was verified by sequencing, and pLPV1ZPlipid::luc was subsequently introduced into *A. baumannii* V15 and *ΔbfmR* strains by transformation.

### Macrocolonies

Bacteria were inoculated directly from an overnight plate using a sterile wooden stick in swimming agarose plates {Mussi, 2010 #29} supplemented with Congo red (40 mg/l) and Coomassie brilliant blue G-250 (20 mg/l). This will be referred as macrocolony media in the text. Plates were incubated at the indicated temperatures and entrainment schedules, and the development of colony morphology and coloration was analyzed.

### Image processing

Raw images were processed using a custom macro in Fiji (ImageJ 2.16.0/1.54s; Java 1.8.0_322, 64-bit; National Institutes of Health, USA). For RGB images, the color channels were separated and the red channel was selected for further analysis. The remaining channels were discarded.

The selected grayscale image was processed using the Bandpass Filter function, with the large-structure parameter set to 100 pixels, the small-structure parameter set to 3 pixels, and the tolerance set to 5. The autoscale and saturate options were enabled. The resulting intensity values were subsequently normalized to the 0–255 range by subtracting the minimum intensity value and rescaling the data according to the corresponding intensity range. The display range was set to 0–255, and the lookup table was applied. Contrast was then enhanced using the Enhance Contrast function, with 0.5% saturated pixels and normalization enabled. Finally, a median filter with a radius of 1 pixel was applied to reduce local noise. Image intensity values were not inverted during processing.

Following image processing, spatial calibration was performed using a reference distance of 1 cm present in the image. The image scale was adjusted accordingly, allowing distances to be expressed in centimeters. A straight-line selection was then drawn from the center of the macrocolony towards its outer edge, following a radial direction. The grayscale intensity profile along this line was obtained using the Plot Profile function in Fiji/ImageJ. Thus, each profile represented grayscale intensity as a function of radial distance from the center towards the macrocolony periphery. The resulting profiles were exported as tab-delimited text files (TSV) for subsequent analysis in R.

### Processing and graphical representation of spatial intensity profiles

For the analysis of spatial intensity profiles not subjected to time-lapse reconstruction, a separate R script was used. TSV files exported from Fiji/ImageJ were imported using the readr package. The script automatically identified the columns corresponding to distance and grayscale intensity by searching for column names containing the terms "Distance" and "Gray", respectively. Both variables were converted to numeric values.

The datasets were subsequently combined for graphical representation. Spatial intensity profiles were plotted as grayscale intensity (Gray Value) versus radial distance (cm), using a common horizontal axis extending from zero to the maximum distance represented in the datasets and a common vertical range grayscale unit. Each profile was represented by a continuous line connecting the measured values, with individual data points displayed using distinct colors and symbols. A grid and a legend were included to facilitate visual comparison between profiles.

This procedure was used to generate comparative plots of the spatial distribution of grayscale intensity. No additional curve fitting or statistical hypothesis testing was performed by this script.

### Time-lapse analysis

For time-lapse analysis, a dedicated script was used to reconstruct temporal grayscale intensity profiles from spatial intensity measurements. Briefly, the relationship between macrocolony expansion and elapsed time was modeled using a Gompertz growth function. The fitted relationship was then inverted by numerical interpolation to convert spatial positions along the grayscale intensity profile into their corresponding estimated Zeitgeber times (ZT). This procedure allowed the spatial intensity distribution to be represented as a function of time.

The reconstructed temporal profiles were subsequently analyzed using cosinor regression. Sinusoidal models were fitted to the grayscale intensity data to estimate the mesor, amplitude, period, and peak phase of the oscillatory component. Periods ranging from 18 to 33 h were evaluated in 0.01-h increments, and the model with the highest coefficient of determination (R²) was selected. Additionally, a fixed 24-h period model was fitted to the corresponding temporal window to evaluate the presence of a daily component.

### Software and computational tools

Image processing and spatial intensity profile extraction were performed using Fiji (ImageJ 2.16.0/1.54s; Java 1.8.0_322, 64-bit; National Institutes of Health, USA). Data processing, temporal reconstruction, cosinor fitting, and graphical representation were performed using R version 4.5.1 (R Foundation for Statistical Computing, Vienna, Austria; Windows 11, x86_64-w64-mingw32/x64).

The R packages used included readxl (v1.4.5) for importing Excel files, readr (v2.1.5) for importing tab-delimited text files, dplyr (v1.1.4) for data manipulation, and ggplot2 (v3.5.2) for graphical representation.

Computational scripts for image processing, data handling, temporal reconstruction, and graphical representation were developed with assistance from Claude Sonnet 5.4 (Anthropic). All scripts were reviewed, adapted, and validated by the authors, who take responsibility for the accuracy and reproducibility of the analyses.

### Luminescence assays

For all assays, *A. baumannii* cells were cultured in white 96-well plates (Greiner) under static conditions in LB broth (250 μl forwell) from an initial OD_660_ of 0,05. Plates were sealed with a transparent optical film (ThermalSeal RT2RRTM, EXCEL Scientific) to avoid evaporation and contamination, and the seal over each well was perforated twice to avoid condensation and allow oxygen exchange. Cultures were exposed to light-darkness cycles (12 h blue light (bL) and 12 h dark (D)) for 4 days, after which the cultures were released to constant darkness (free-running condition).

All experiments were carried out in temperature-controlled incubators (I-291PF incubator, INGELAB, Argentina). The temperature was kept constant at 23 °C. Temperature fluctuations in the incubator due to lights being on or off were less than 0.5 °C. The luminescence of each well was integrated for 10 s every 30 min (Berthold Centro LB 960 microplate luminometer, Berthold Technologies). Microwin 2000 software version 4.43 (Mikrotek-441 Laborsysteme) was programmed to leave the plate outside the luminometer after each recording to expose *A. baumannii* cells to the environmental cues. It should be noted that blue light is not expected to affect luciferase activity measurement, since blue light application is spatially and temporally separated from luciferase emission detection. In fact, bioluminescence was measured inside the luminometer equipment, while the plate was automatically ejected between readings, for exposure to blue light. In all cases, 1 sample = 1 well of a 96-well plate.

Under bLD conditions, any luminescent signal of a sample with a period of 24 h and an R^2^ adjustment ≥ 0.5 was considered to be “synchronized”. In the case of DD conditions, any luminescent signal with a period range between 18 and 33 h and an R^2^ adjustment ≥ 0.5, which had previously synchronized to the bLDcycle, was considered to be “rhythmic”. We considered “entrained” samples to be those rhythmic samples whose acrophases in FR conditions had a difference of less than 3 h with respect to that of the entrainment conditions. To avoid confusion, the following nomenclature is used in this work: “percentage of synchronized” means the number of synchronized samples over the total number of samples tested; “percentage of rhythmic under DD” means the number of rhythmic samples over the total number of samples tested; and “percentage of entrained” represents the number of entrained samples over the number of rhythmic samples.

We used CircaLuc {Spiousas, 2025 #1081} software to analyze rhythmic data (code is available on Zenodo at link https://doi.org/10.5281/zenodo.16740196).

### Biofilm assays

For biofilm assays, a dilution in fresh LB broth to OD_660_= 0.05 of an overnight shaking culture grown at 37 °C of each strain of interest medium was inoculated into 96 96-well plate. The cultures were then incubated for 4 days statically in 12bLD:12D photocycle (LD4), and a 5th day in DD (DD1) at 23 °C. Wall biofilms, i.e., biofilms that form in the liquid-plastic interphase, were visualized and quantified by crystal violet staining (Fig. S11 D), as described in Mussi et al., 2010. Briefly, the supernatant of each well at each condition (n = 5) was aspirated and rinsed thoroughly with distilled water. Then, a 0.1% crystal violet solution was added and incubated for 1 hour, after which the wells were rinsed again thoroughly with distilled water. The biofilms attached to the tube walls were visualized and photographed, and then solubilized using an 80:20 ethanol–acetone solution. The OD_580_/OD_660_ ratio was used to normalize the amount of biofilm formed to the total cell content of each sample tested to avoid variations due to differences in bacterial growth under different experimental conditions.

## ACKNOWLEDGEMENTS

This work was supported by grants from the Agencia Nacional de Promoción Científica y Tecnológica to MAM (PICT 2019-01484). AND and JD are supported by UKRI-BBSRC (BB/X512229/1, BB/Z516636/1, Institute Strategic Programme BRiC BB/X01102X/1). MAM, BPM and DG are career investigators of CONICET, while VP and RAG are fellows from the same institution.

