## Supplementary Material for "The BlsA-BfmR system participates in entrainment and the circadian clock mechanism of the critical human pathogen *Acinetobacter baumannii*"

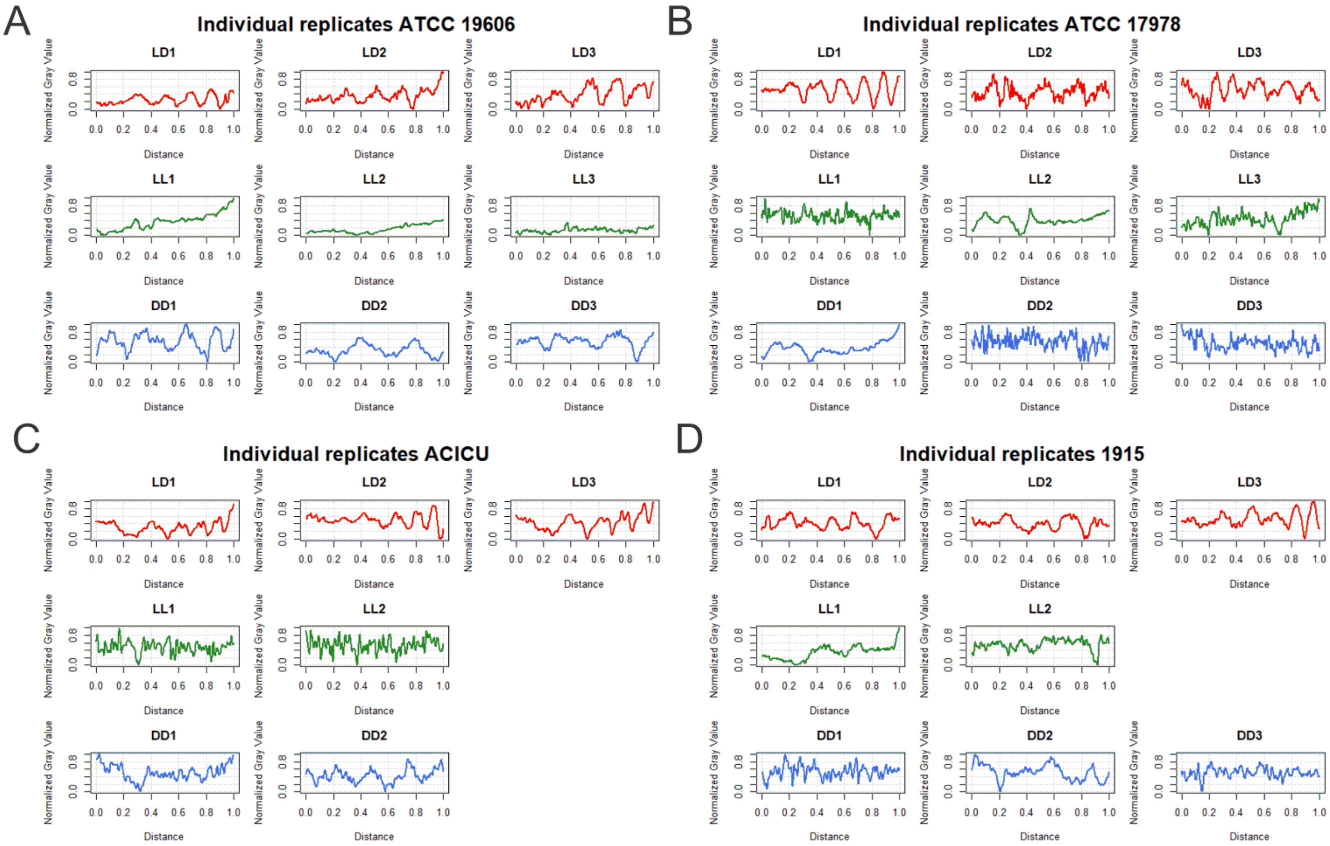


**Fig. S1.** Individual replicates of macrocolonies shown in Fig. 1, under each illumination condition, i.e. LD, LL and DD. The images were first transformed to grey scale, and then the differential grey values were quantified from the center to the end of the macrocolony using Fiji (ImageJ), and plotted using the ggplot2 package within R {Wickham, 2016 #1110}.

# 19606

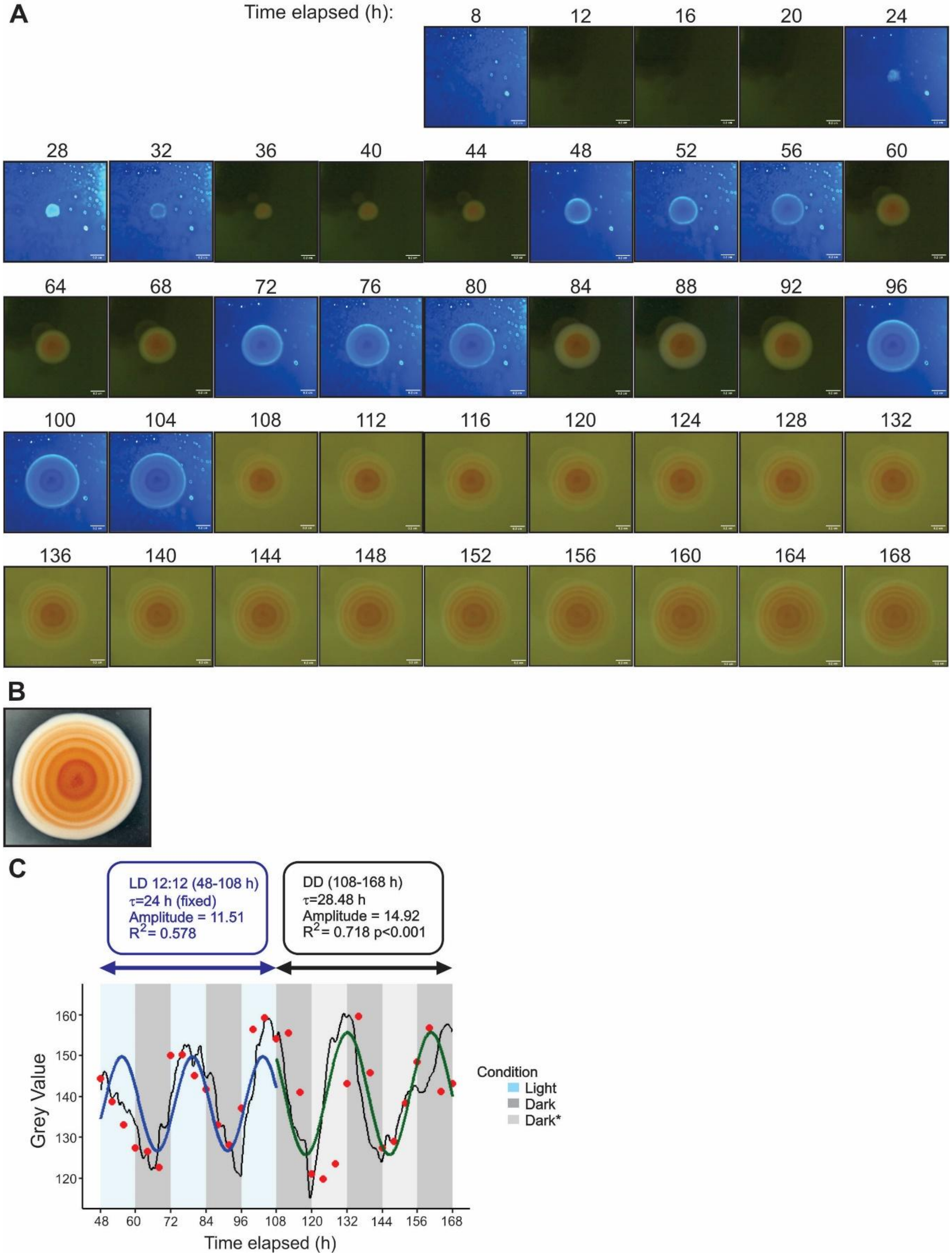


A
Time elapsed (h):
8 12 16 20 24
28 32 36 40 44 48 52 56 60
64 68 72 76 80 84 88 92 96
100 104 108 112 116 120 124 128 132
136 140 144 148 152 156 160 164 168
B
C
LD 12:12 (48-108 h)
$\tau$=24 h (fixed)
Amplitude = 11.51
$R^2$= 0.578
DD (108-168 h)
$\tau$=28.48 h
Amplitude = 14.92
$R^2$= 0.718 p<0.001
Grey Value
160
150
140
130
120
48 60 72 84 96 108 120 132 144 156 168
Time elapsed (h)
Condition
Light
Dark
Dark*

**Fig. S2. Time-lapse analysis of rhythmic ring formation in *A. baumannii* ATCC 19606 macrocolonies. (A)** Images acquired every 4 h during four days of 12 h light/12 h dark (12L:12D) cycles followed by three days of constant darkness (DD). Numbers indicate the time elapsed from the beginning of the experiment (h). **(B)** Macrocolony showing concentric rings at the end of the experiment. **(C)** Temporal profile of ring formation reconstructed by integrating spatial and temporal information from time-lapse images. Red dots indicate experimental values; blue and green curves represent cosinor fits under LD and DD, respectively. Significant oscillations were detected under LD and DD (period = 28.48 h, $R^2 = 0.718$, $p < 0.001$).

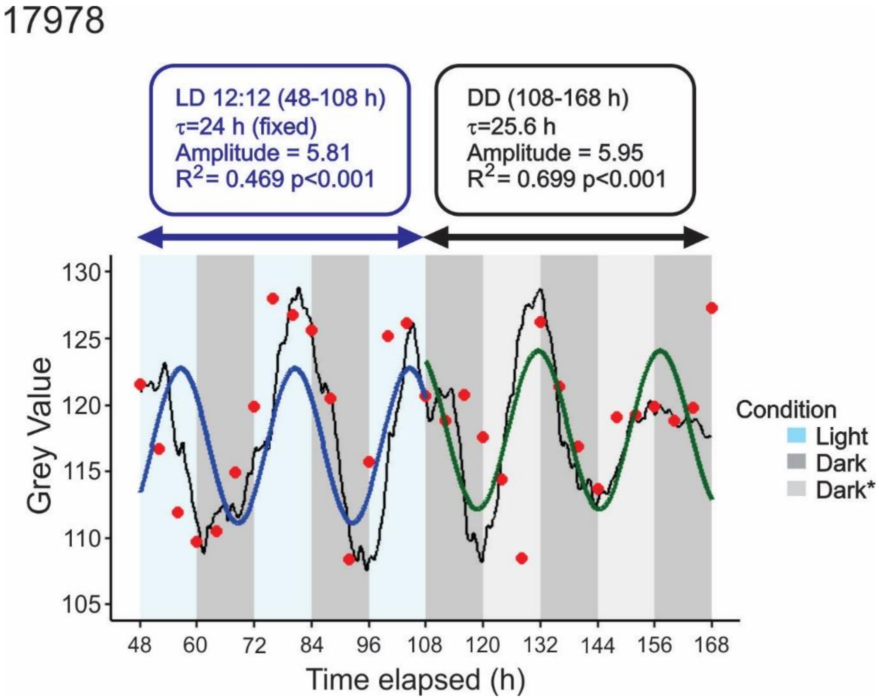



**Fig. S3. Time-lapse analysis of rhythmic ring formation in *A. baumannii* ATCC 17978 macrocolonies.** Temporal profile of ring formation reconstructed by integrating spatial and temporal information from time-lapse images. Red dots indicate experimental values; blue and green curves represent cosinor fits under LD and DD, respectively. Significant oscillations were detected under LD and DD (period = 25.6 h, $R^2 = 0.699$, $p < 0.001$).

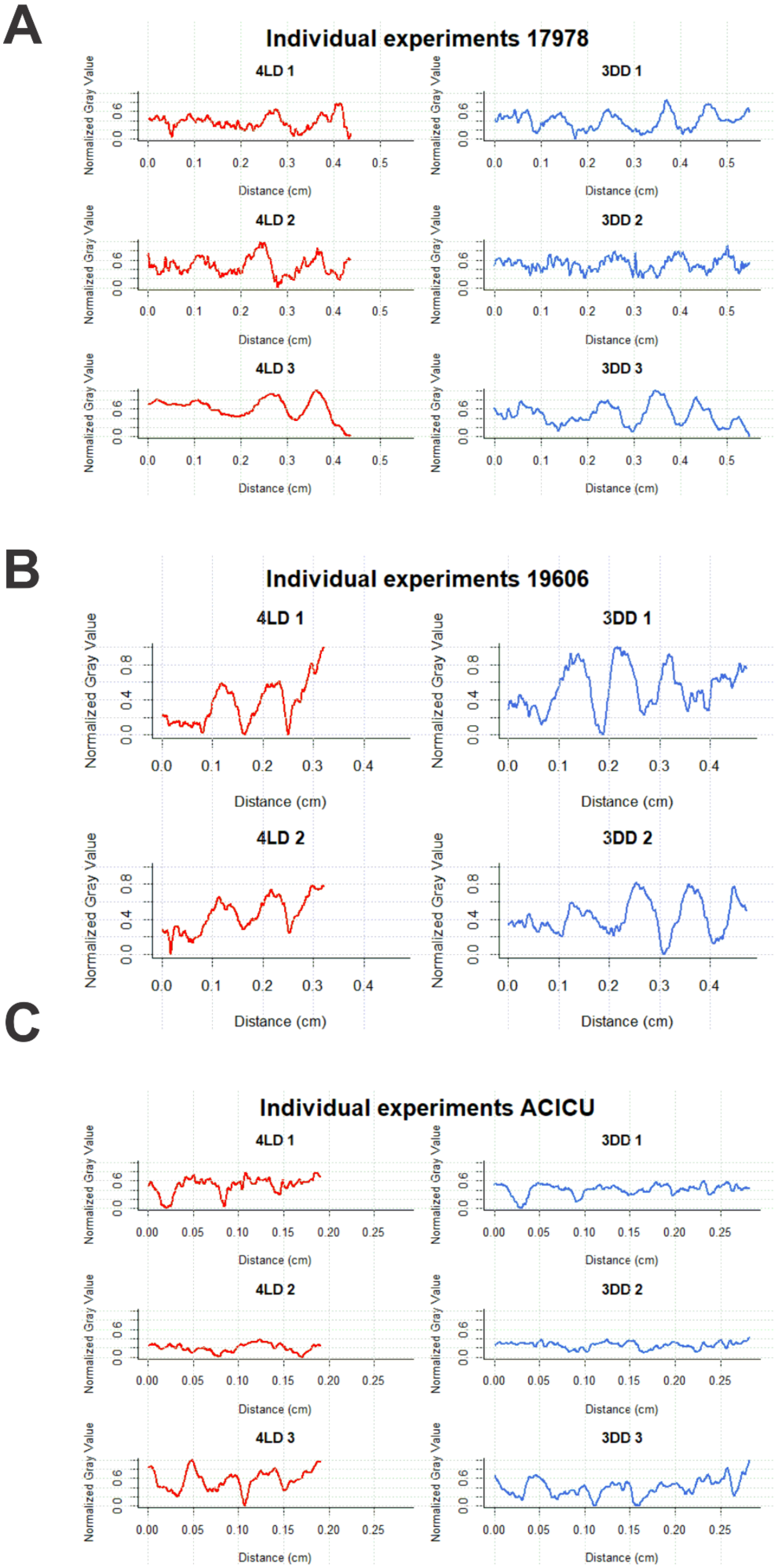

A
Individual experiments 17978
4LD 1
Normalized Gray Value
0.0 0.6
0.0 0.1 0.2 0.3 0.4 0.5
Distance (cm)
3DD 1
Normalized Gray Value
0.0 0.6
0.0 0.1 0.2 0.3 0.4 0.5
Distance (cm)
4LD 2
Normalized Gray Value
0.0 0.6
0.0 0.1 0.2 0.3 0.4 0.5
Distance (cm)
3DD 2
Normalized Gray Value
0.0 0.6
0.0 0.1 0.2 0.3 0.4 0.5
Distance (cm)
4LD 3
Normalized Gray Value
0.0 0.6
0.0 0.1 0.2 0.3 0.4 0.5
Distance (cm)
3DD 3
Normalized Gray Value
0.0 0.6
0.0 0.1 0.2 0.3 0.4 0.5
Distance (cm)
B
Individual experiments 19606
4LD 1
Normalized Gray Value
0.0 0.4 0.8
0.0 0.1 0.2 0.3 0.4
Distance (cm)
3DD 1
Normalized Gray Value
0.0 0.4 0.8
0.0 0.1 0.2 0.3 0.4
Distance (cm)
4LD 2
Normalized Gray Value
0.0 0.4 0.8
0.0 0.1 0.2 0.3 0.4
Distance (cm)
3DD 2
Normalized Gray Value
0.0 0.4 0.8
0.0 0.1 0.2 0.3 0.4
Distance (cm)
C
Individual experiments ACICU
4LD 1
Normalized Gray Value
0.0 0.6
0.00 0.05 0.10 0.15 0.20 0.25
Distance (cm)
3DD 1
Normalized Gray Value
0.0 0.6
0.00 0.05 0.10 0.15 0.20 0.25
Distance (cm)
4LD 2
Normalized Gray Value
0.0 0.6
0.00 0.05 0.10 0.15 0.20 0.25
Distance (cm)
3DD 2
Normalized Gray Value
0.0 0.6
0.00 0.05 0.10 0.15 0.20 0.25
Distance (cm)
4LD 3
Normalized Gray Value
0.0 0.6
0.00 0.05 0.10 0.15 0.20 0.25
Distance (cm)
3DD 3
Normalized Gray Value
0.0 0.6
0.00 0.05 0.10 0.15 0.20 0.25
Distance (cm)

**Fig. S4.** Individual replicates of macrocolonies shown in Fig. 2A, at each condition, i.e. 4LD + 3DD. The images were first transformed to grey scale, and then the differential grey values were quantified from the center to the end of the macrocolony using Fiji (ImageJ), and plotted using the ggplot2 package within R {Wickham, 2016 #1110}.

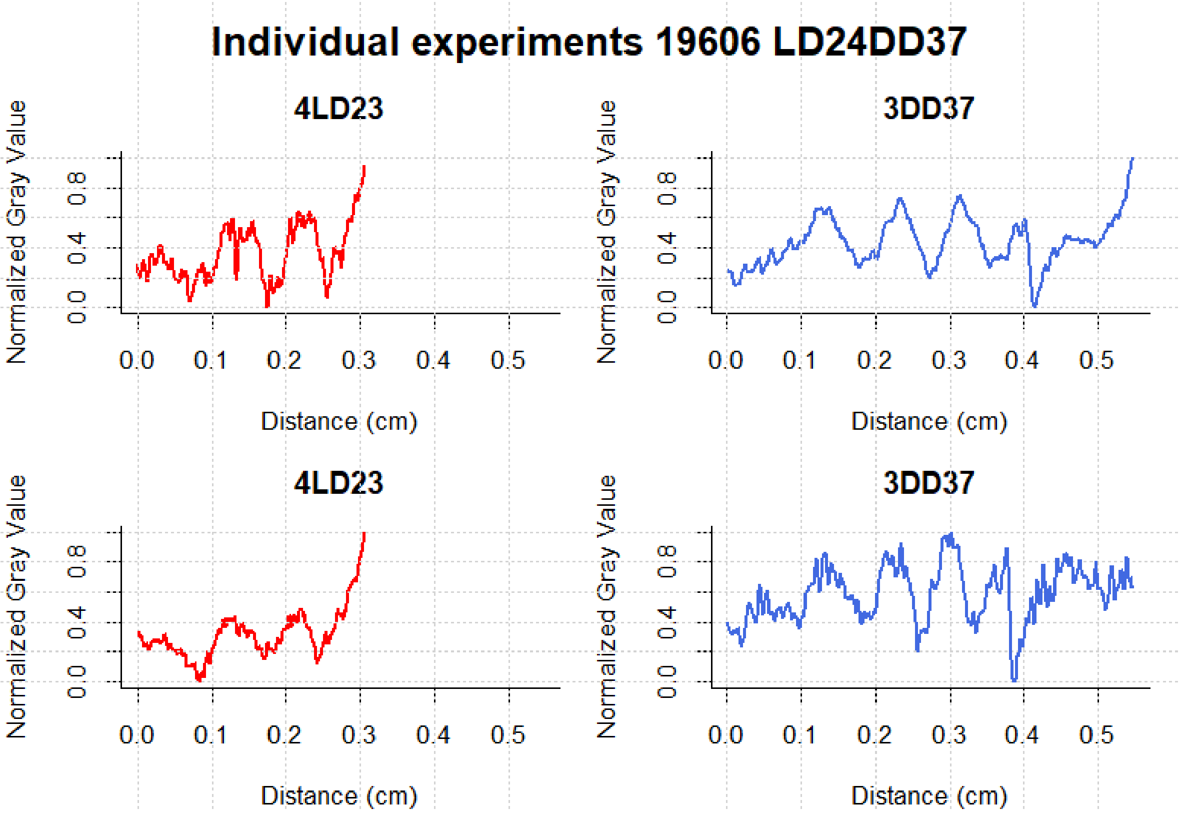



**Fig. S5.** Individual replicates of macrocolonies shown in Fig. 3A, at each condition, i.e. 4LD at 24ºC + 3DD at 37ºC. The images were first transformed to grey scale, and then the differential grey values were quantified from the center to the end of the macrocolony using Fiji (ImageJ), and plotted using the ggplot2 package within R {Wickham, 2016 #1110}.

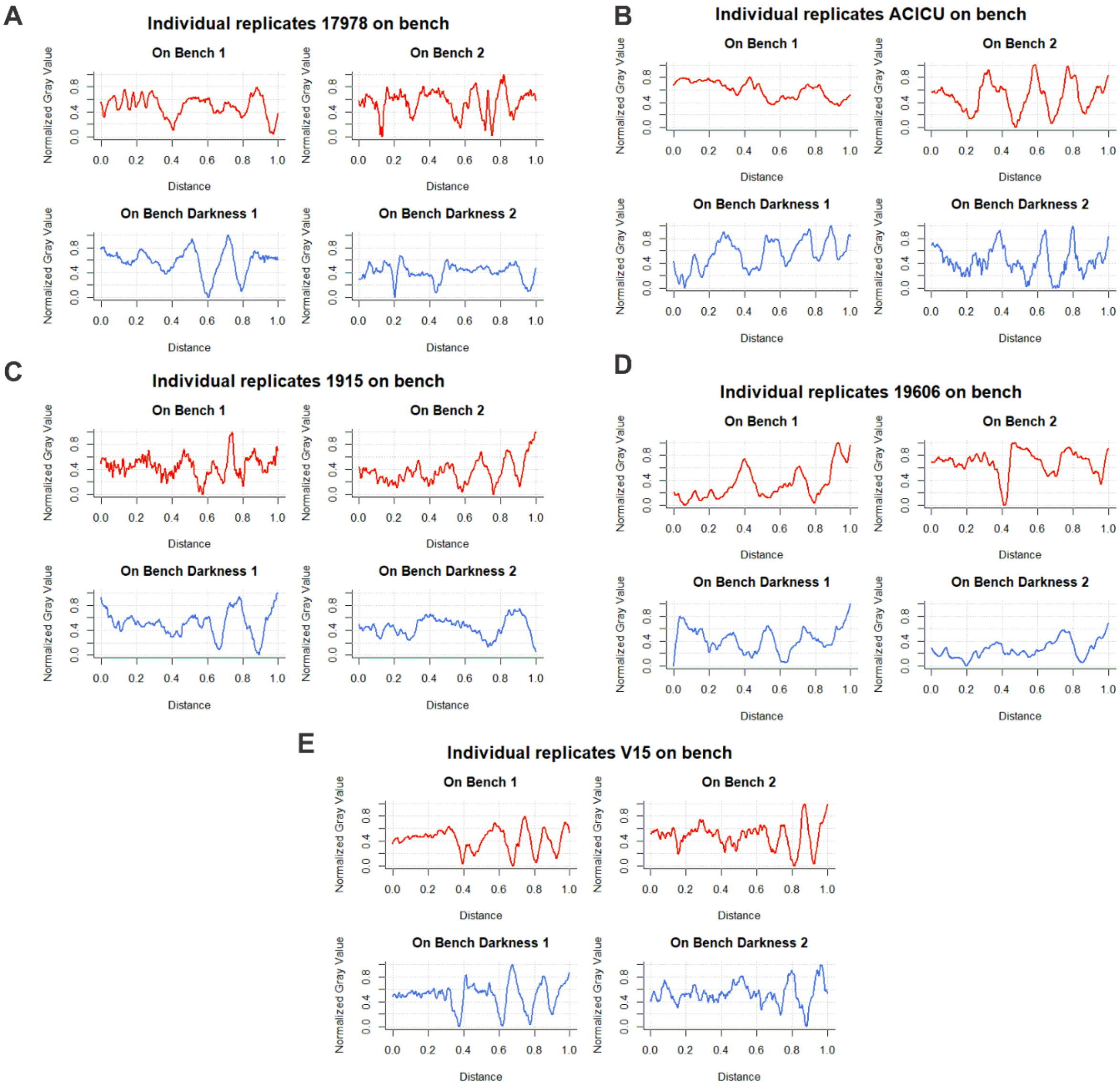


**Fig. S6.** Individual replicates of macrocolonies shown in Fig. 3B. Bacteria were cultured for 6 days in microcolony media on the bench exposed to environmental illumination and temperature conditions or incubated in the same place in constant darkness. The images were first transformed to grey scale, and then the differential grey values were quantified from the center to the end of the macrocolony using Fiji (ImageJ), and plotted using the ggplot2 package within R {Wickham, 2016 #1110}.

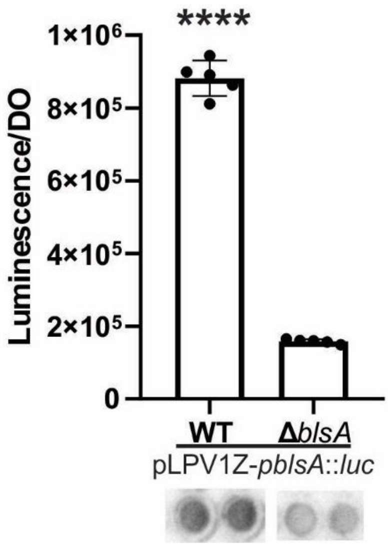


**Figure S7. BlsA is under positive feed-back loop.** Bioluminescence determined from a luciferase *blsA*-promoter fusion present in plasmid pLPV1Z (pLPV1Z-p*blsA*::*luc*) in 17978 wt and *ΔblsA* strains harboring pLPV1Z-p*blsA*::*luc*, t test $p<0.005$. At the bottom are indicated representative luminescence signal from single 96-microplate wells of the corresponding strains detected using an Amersham Imager 600 (GE Healthcare).

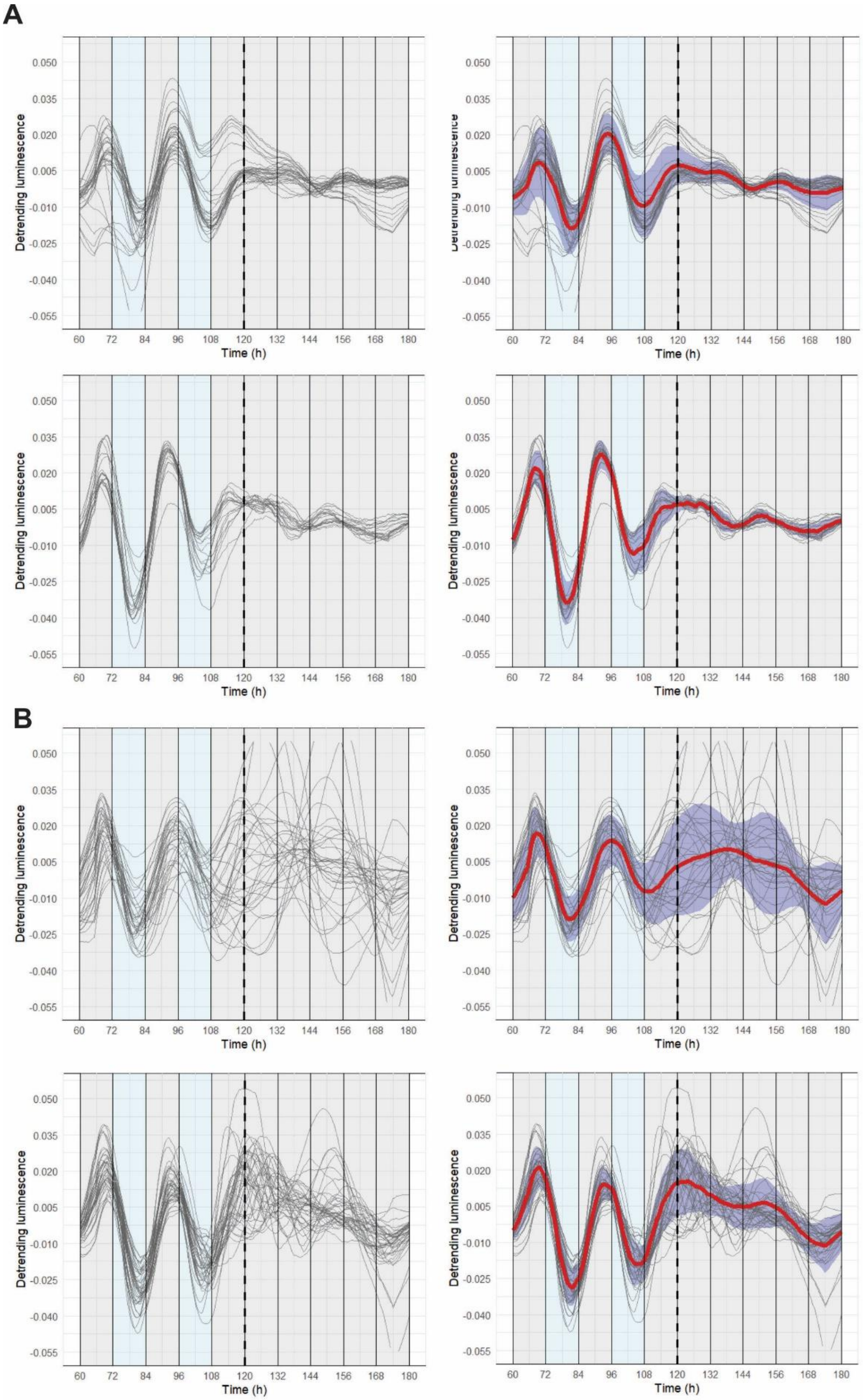

A
Detrending luminescence
0.050
0.035
0.020
0.005
-0.010
-0.025
-0.040
-0.055
60 72 84 96 108 120 132 144 156 168 180
Time (h)
Detrending luminescence
0.050
0.035
0.020
0.005
-0.010
-0.025
-0.040
-0.055
60 72 84 96 108 120 132 144 156 168 180
Time (h)
Detrending luminescence
0.050
0.035
0.020
0.005
-0.010
-0.025
-0.040
-0.055
60 72 84 96 108 120 132 144 156 168 180
Time (h)
Detrending luminescence
0.050
0.035
0.020
0.005
-0.010
-0.025
-0.040
-0.055
60 72 84 96 108 120 132 144 156 168 180
Time (h)
B
Detrending luminescence
0.050
0.035
0.020
0.005
-0.010
-0.025
-0.040
-0.055
60 72 84 96 108 120 132 144 156 168 180
Time (h)
Detrending luminescence
0.050
0.035
0.020
0.005
-0.010
-0.025
-0.040
-0.055
60 72 84 96 108 120 132 144 156 168 180
Time (h)
Detrending luminescence
0.050
0.035
0.020
0.005
-0.010
-0.025
-0.040
-0.055
60 72 84 96 108 120 132 144 156 168 180
Time (h)
Detrending luminescence
0.050
0.035
0.020
0.005
-0.010
-0.025
-0.040
-0.055
60 72 84 96 108 120 132 144 156 168 180
Time (h)

**Figure S8. *blsA* promoter–driven luminescence rhythmicity is impaired in *ΔbfmR* mutants under entrained and FR conditions. A.** Reporter activity of *A. baumannii* V15 pLPV1Z-p*blsA*::*luc* populations. The graphs shows all traces of each of two independent experiments: *A. baumannii* V15 pLPV1Z-p*blsA*::*luc*, replicate 1: n = 31 (top row) and replicate 2: n =32 (bottom row). **B.** Reporter activity of *A. baumannii* V15 *ΔbfmR* pLPV1Z-p*blsA*::*luc* populations. The graphs show all traces of each of two independent experiments: *A. baumannii* V15 *ΔbfmR* pLPV1Z-p*blsA*::*luc*, Replicate 1: n = 40; Replicate 2: n =46). The cultures were incubated in bLD cycles for 4 days and then released to DD. Black/blue bars indicate dark/light periods. Luminescence signals are shown as all traces (left panels) and as mean ± SD (red line and shadow, respectively; right panels), and the individual wells are represented in grey lines.

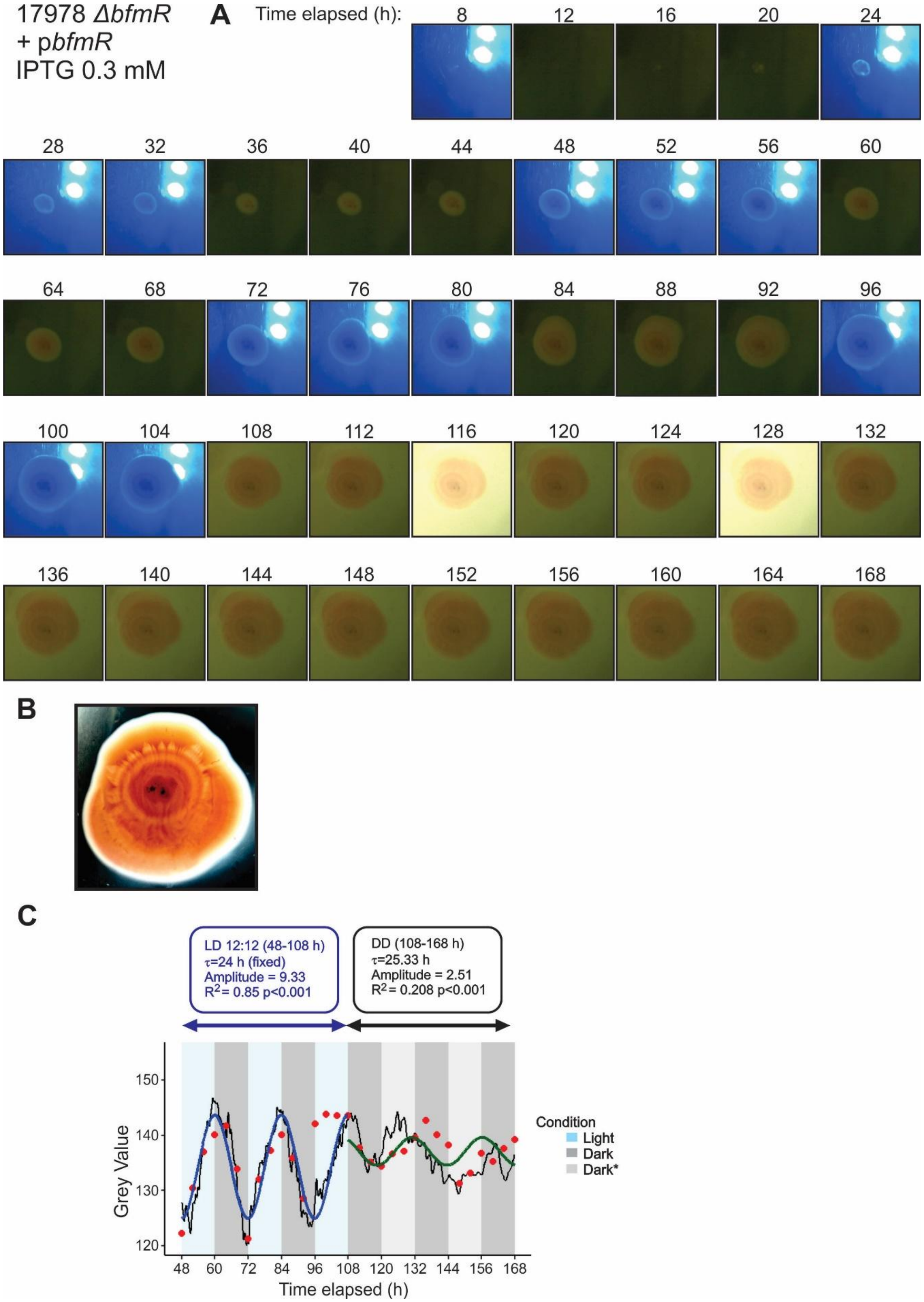

17978 *ΔbfmR*
+ p*bfmR*
IPTG 0.3 mM
A
Time elapsed (h):
8 12 16 20 24
28 32 36 40 44 48 52 56 60
64 68 72 76 80 84 88 92 96
100 104 108 112 116 120 124 128 132
136 140 144 148 152 156 160 164 168
B
C
LD 12:12 (48-108 h)
$\tau$=24 h (fixed)
Amplitude = 9.33
$R^2$= 0.85 p<0.001
DD (108-168 h)
$\tau$=25.33 h
Amplitude = 2.51
$R^2$= 0.208 p<0.001
Grey Value
150
140
130
120
48 60 72 84 96 108 120 132 144 156 168
Time elapsed (h)
Condition
Light
Dark
Dark*

**Fig. S9. Time-lapse analysis of rhythmic ring formation in *A. baumannii* 17978 *ΔbfmR* p*bfmR* macrocolonies. (A)** Images acquired every 4 h during four days of 12 h light/12 h dark (12L:12D) cycles followed by three days of constant darkness (DD). Numbers indicate the time elapsed from the beginning of the experiment (h). **(B)** Macrocolony showing concentric rings at the end of the experiment. **(C)** Temporal profile of ring formation reconstructed by integrating spatial and temporal information from time-lapse images. Red dots indicate experimental values; blue and green curves represent cosinor fits under LD and DD, respectively. Significant oscillations were detected under LD and DD (period = 25.33 h, $R^2 = 0.208$, $p < 0.001$).

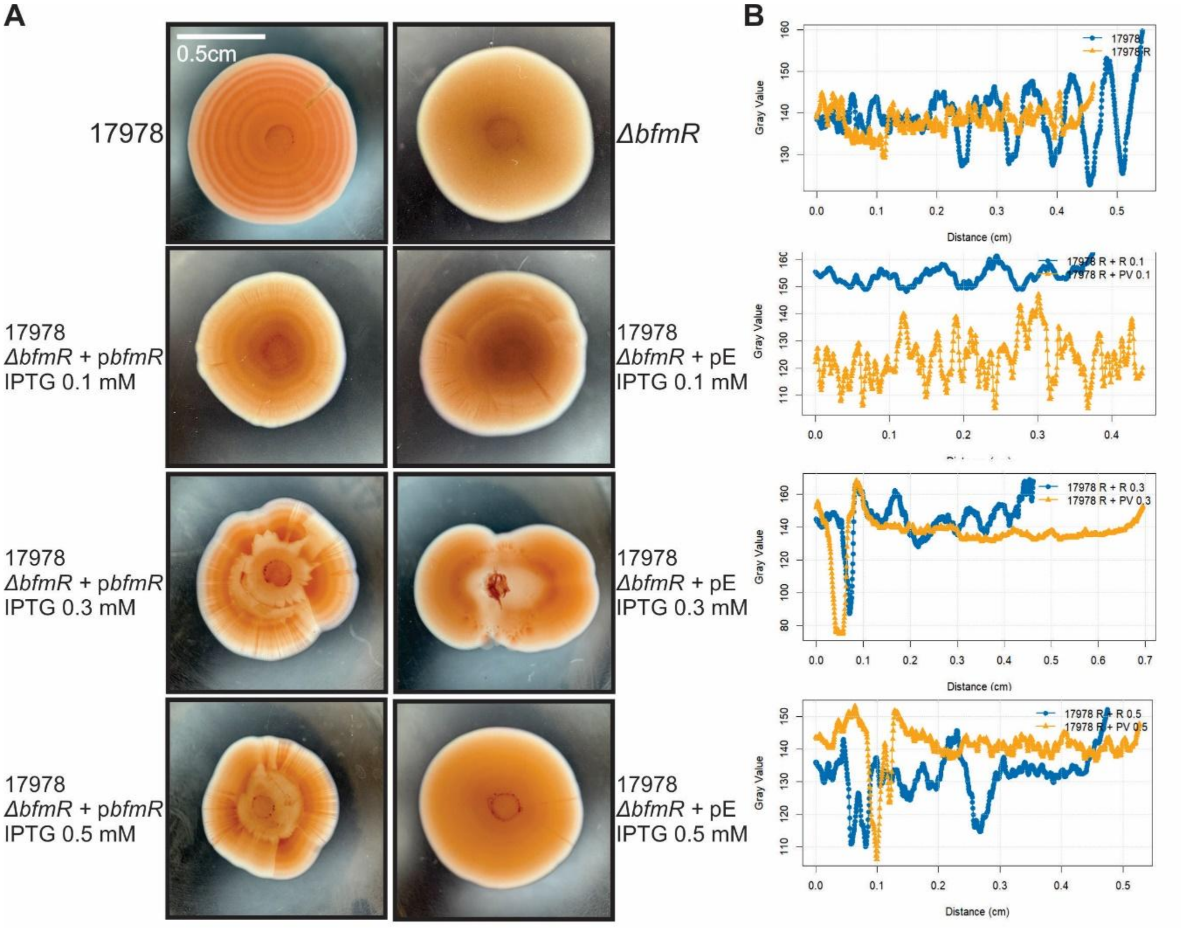

**Fig. S10. BfmR are required for rhythmic ring formation. A.** Ring patterns in macrocolonies of *A. baumannii* ATCC 17978, its isogenic *ΔbfmR*, and the complemented *ΔbfmR* strain carrying a plasmid-borne wild-type *bfmR* allele expressed from an IPTG-inducible promoter, following 7 days of bLD entrainment. **B.** The photographs were first transformed to grey scale, and then the differential grey values were quantified from the center to the end of the macrocolony using Fiji (ImageJ), and plotted using the GG plot package available at R {Wickham, 2016 #1110}.

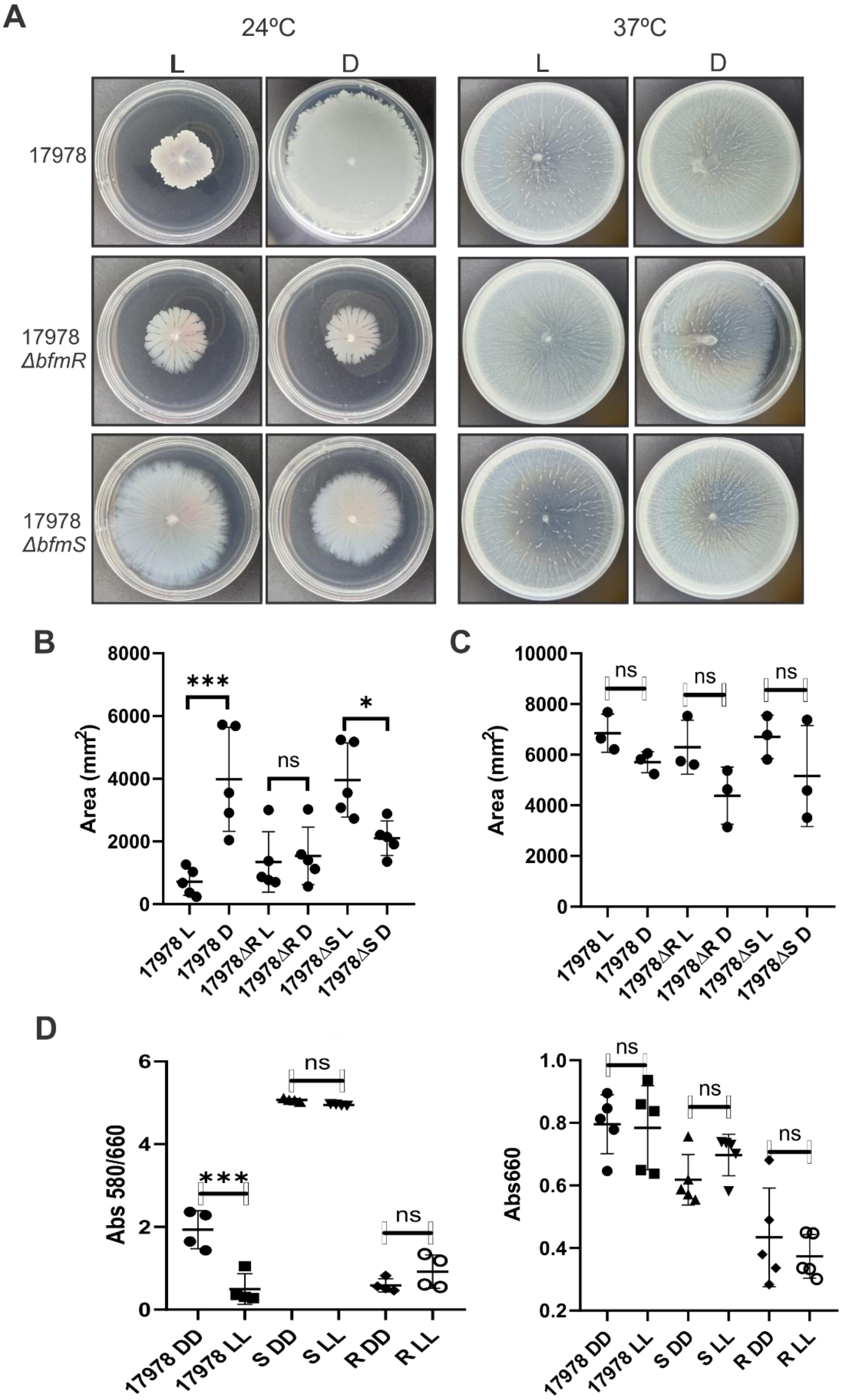


A
24ºC
37ºC
L
D
L
D
17978
17978 ΔbfmR
17978 ΔbfmS
B
Area (mm²)
8000
6000
4000
2000
0
***
ns
*
17978 L
17978 D
17978ΔR L
17978ΔR D
17978ΔS L
17978ΔS D
C
Area (mm²)
10000
8000
6000
4000
2000
0
ns
ns
ns
17978 L
17978 D
17978ΔR L
17978ΔR D
17978ΔS L
17978ΔS D
D
Abs 580/660
6
4
2
0
***
ns
ns
17978 DD
17978 LL
S DD
S LL
R DD
R LL
Abs660
1.0
0.8
0.6
0.4
0.2
ns
ns
ns
17978 DD
17978 LL
S DD
S LL
R DD
R LL

**Fig. S11. *ΔbfmR* and *ΔbfmS* mutants are motile and can form biofilms.** We then evaluated whether *ΔbfmR* and *ΔbfmS* mutants are able to move and form biofilms in swimming plates and polystyrene 96 wells microplates under constant illumination or darkness, at 23ºC. Our results show that the *ΔbfmR* mutant loses its ability to photoregulate motility, behaving both under blue light and darkness as the wild type under constant illumination (Fig. S11A), while the *ΔbfmS* mutant showed higher motility under blue light than in the dark at 23ºC. At 37ºC, all strains at moved covering the whole plates at all conditions (Fig. S1A). The ability of *ΔbfmR* and *ΔbfmS* mutants to move and form biofilms indicates that their inability to form macrocolony rings is not due to defects in either process.

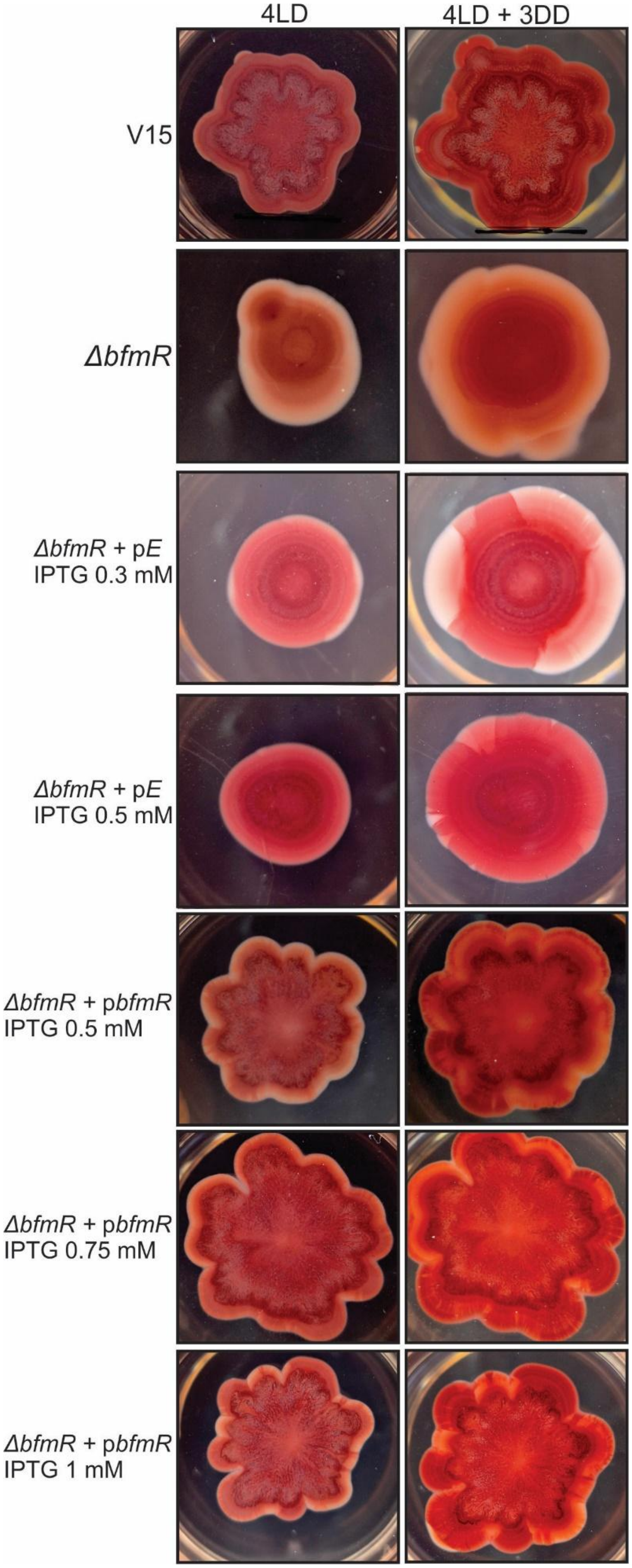

4LD
4LD + 3DD
V15
*ΔbfmR*
*ΔbfmR* + p*E*
IPTG 0.3 mM
*ΔbfmR* + p*E*
IPTG 0.5 mM
*ΔbfmR* + p*bfmR*
IPTG 0.5 mM
*ΔbfmR* + p*bfmR*
IPTG 0.75 mM
*ΔbfmR* + p*bfmR*
IPTG 1 mM

**Fig. S12. BfmR is required for endogenous rhythmicity in ring formation.** Ring patterns in macrocolonies of *A. baumannii* V15 strain, its isogenic *ΔbfmR* mutant, and the complemented *ΔbfmR* strain carrying the empty plasmid (pE) or a plasmid-borne wild-type *bfmR* allele expressed from an IPTG-inducible promoter, following 4 days of bLD entrainment and 3 days in DD at 23°C. IPTG concentrations are indicated at the left margin. The photographs were first transformed to grey scale, and then the differential grey values were quantified from the center to the end of the macrocolony using Fiji (ImageJ), and plotted using the GG plot package available at R {Wickham, 2016 #1110}.

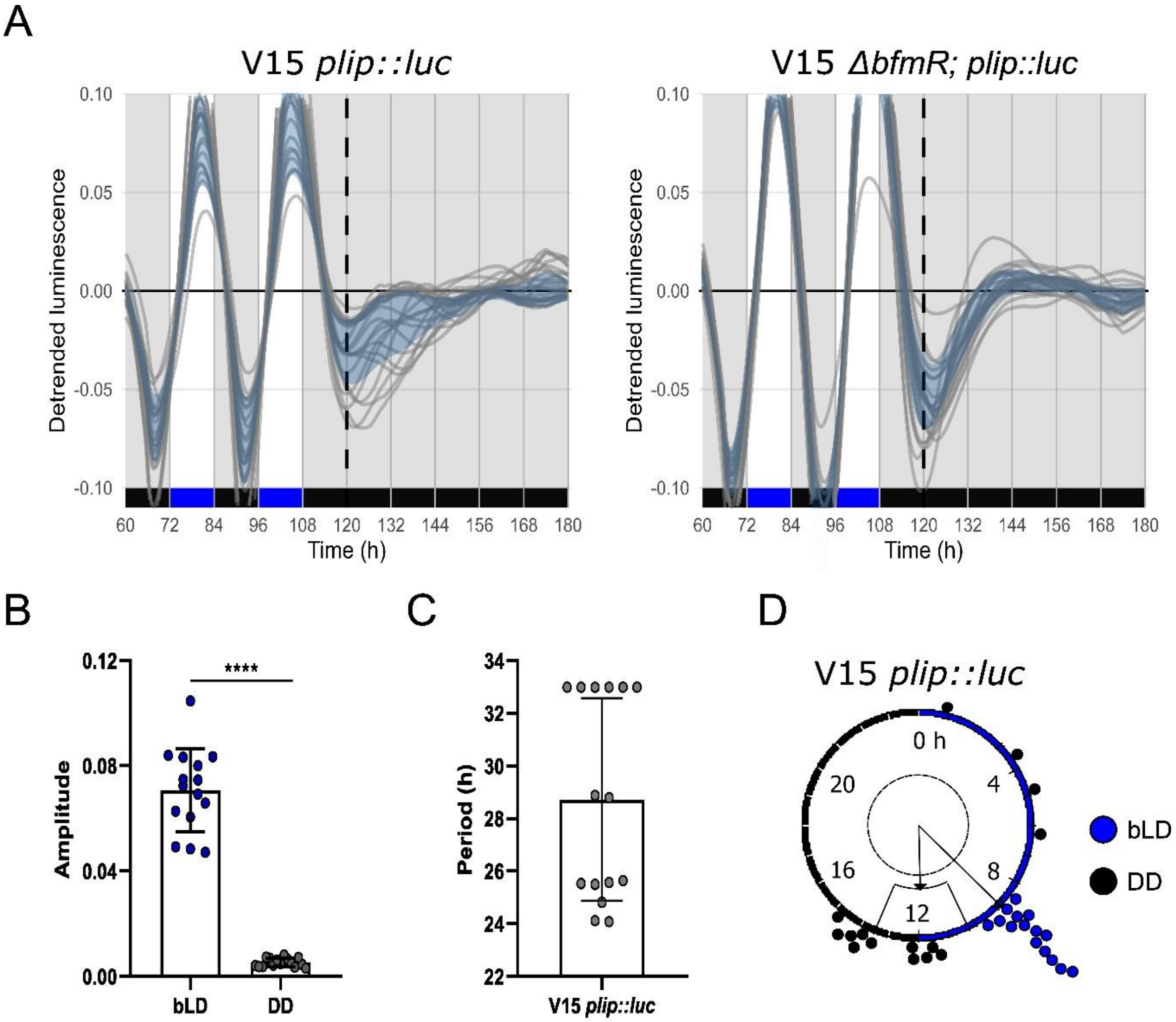



**Fig. S13.** lipids promoter–driven luminescence rhythmicity is impaired in V15 wild type and *ΔbfmR* mutants under FR conditions. (A) Reporter activity of *A. baumannii* V15 pLPV1Z-p*lip*::*luc* (n = 22) and *ΔbfmR* pLPV1Z-p*lip*::*luc* (n = 22) populations. Thin grey lines, individual replicates; blue areas, SD. The cultures were incubated in bLD cycles for 4 days and then released to DD. Black/blue bars indicate dark/light periods, respectively. (B) Average amplitude of the luminescence rhythm of rhythmic populations of *A. baumannii* V15 pLPV1Z-p*lip*::*luc* (n = 15). Data are shown as mean ± SD. Paired t test, **** $p<0,0001$. (C) Average endogenous period of rhythmic populations of A. baumannii V15 pLPV1Z-p*lip*::*luc* ($28.7 \pm 3.8$ h, n = 15). (D) Rayleigh plots showing the phase of the bioluminescent peak under cyclic conditions (bLD, blue dots) and the bioluminescent peak on the first day of release to FR (DD, black dots) for the rhythmic population of *A. baumannii* V15 pLPV1Z-plip::*luc* (bLD: ZT8.9 ± 0.27 h, $R = 0.99$; and DD: CT11.9 ± 3.6 h, $R = 0.55$, $n = 15$). Lines represent the average peak phase of p*lip*::*luc* activity (mean vectors for the circular distributions) of each group. The length of the vector represents the strength of the phase clustering, while the angle of the vector represents the mean phase. Individual data points are plotted outside the circle. The central circle represents the threshold for $p = 0.05$.

| Strain | Reporter | N Total | N Synchronized | N Rhythmic | N Entrained | Reference to figure in main text |
|---|---|---|---|---|---|---|
| *A. baumannii* V15 | *pblsA::luc* | 63 | 56 (88.88%) | 45 (71.42%) | 7(11.11%) | LD-DD Fig. 9A-G; Fig. S1A |
| *A. baumannii* V15 *ΔbfmR* | *pblsA::luc* | 86 | 60 (69.76%) | 26 (30.23%) | 3 (3.48%) | LD-DD Fig. 9A-G; Fig. S1B |
| *A. baumannii* V15 | *plipids::luc* | 22 | 22 (100%) | 15 (68%) | 6 (27%) | |
| *A. baumannii* V15 *ΔbfmR* | *plipids::luc* | 22 | 22 (100%) | 0 | 0 | |
| *A. baumannii* 17978 | *pblsA::luc* | 62 | 41 (66.12%) | 27 (43.54%) | 0 | |
| *A. baumannii* 17978*ΔbfmR* | *pblsA::luc* | 62 | 5 (8.06%) | 3 (4.83%) | 0 | |

**Supplementary Table 1. Summary of sample sizes.** Condition: LD-DD: bLD photoperiod followed by continuous darkness; DD: continuous darkness. See the text for details. Number of samples (N Synchronized = number of samples exhibiting a 24-h period and an $R^2$ adjustment ≥ 0.5 under cyclic training conditions, N Rhythmic = number of samples exhibiting circadian rhythmicity under free-running conditions, N Entrained = number of samples exhibiting acrophases in FR conditions with a difference of less than 3 h with respect to that of the entrainment conditions, N Total = total number of samples; 1 sample = 1 well of a 96-well plate), and strains. In this work, we used the following nomenclature: “percentage of synchronized” means the number of synchronized samples over the total number of samples tested; “percentage of rhythmic under DD” means the number of rhythmic samples over the total number of samples tested; and “percentage of entrained” represents the number of entrained samples over the number of rhythmic samples.

**Table S2.** Criteria for defining clock components and oscillators, based in Aronson et al., 1994.

| Component/Criteria | | BfmR | BlsA |
| --- | --- | --- | --- |
| **i** | Mutations in the component should affect canonical clock properties and null mutations should abolish normal rhythmicity | Yes<br><br>Abolishes rhythmicity | yes<br><br>Abolishes synchronization to LD |
| Evidence location | | This work- Figs. 3C; 4; S8;S13 | Permingeat *et al.*, 2025 |
| ii | The amount (activity) of the component must oscillate in a self-sustained manner with an appropriate periodicity | In progress | yes |
| Evidence location | | | Permingeat *et al.*, 2025 |
| iii | Induced changes in the amount (activity) of the component must (by feedback) act to change the amount (activity) of the component | BfmR positively modulates expression of its own operon *bfmRS*, and this activation depends on its phosphorylation state | Yes |
| Evidence location | | Palethorpe et al., 2022; Draughn et al., 2018; Raustad et al., 2025 | This work (Fig. S7) |
| iv | The phase of the component's oscillation must be reset by shifts in the light-dark growth regimen, and conversely, the overt rhythm must be reset by changes in the | *bfmR* mutant +p*bfmR* with different iptg levels change the amplitude and phase of rings in macrocolonies | yes |

| | | | |
|---|---|---|---|
| | amount (activity) of the component | | |
| Evidence Location | | This work- Fig. 3C and Fig. S10 | Permingeat et al., 2025 |
| v | Prevention of the component's oscillation should result in loss of the overt rhythm | Yes<br>High IPTG levels impair rhythmicity | Yes, for synchronization |
| Evidence Location | | unpublished | Permingeat et al., 2025 |

There should be no degree of constitutive expression that will support rhythmicity. Thus, to establish the identity of a clock component, it is necessary to demonstrate that an oscillation in the component is necessary for the overt rhythm, that the activity of the component feeds back to affect its own activity, and that step changes in the components activity set the phase of the clock.
